# Deep Connectivity of Unproductive Splicing Networks Shapes Gene Expression in Cancer

**DOI:** 10.64898/2026.12.07.771916

**Authors:** Ekaterina Chernyavskaya, Antonina Kuznetsova, Lev Zavileyskiy, Dmitry A. Skvortsov, Olga A. Dontsova, Dmitri D. Pervouchine

## Abstract

Unproductive splicing is a form of post-transcriptional gene regulation in which alternative splicing generates transcripts containing premature stop codons, leading to their degradation by nonsense-mediated mRNA decay (NMD) pathway. It plays diverse roles in cancer due to global changes in NMD activity, altered RNA-binding protein (RBP) expression, and disruption of auto- and cross-regulatory loops. Coordinated upregulation of multiple RBPs is a frequently observed hallmark of cancer. Here, we characterize unproductive splicing by leveraging TCGA datasets and large panels of RBP perturbation assays to construct a coexpression network involving RBPs. Its architecture differs markedly from that described for transcriptional regulatory networks, in which RBPs form a densely coexpressed core with no distinct hubs. Knockdown experiments followed by RNA-seq under NMD active and inhibited conditions for six RBP revealed a non-random set of recurrently dysregulated genes that respond to perturbations of multiple RBPs. These findings are consistent with the model, in which disruptions of individual autoregulatory feedback loops propagate through a highly interconnected regulatory network, causing reduced production of NMD-sensitive isoforms and producing widespread upregulation of RBPs. This study offers an alternative view of cancer as a collection of convergent pathological phenotypes emerging from small disruptions amplified by transitive network effects.

## Introduction

The nonsense-mediated mRNA decay (NMD) pathway is a quality control system that eliminates transcripts harboring premature termination codons (PTCs) [1, 2]. Beyond preventing the synthesis of potentially harmful proteins, NMD also plays a major role in regulating the expression levels of a substantial subset of genes by a mechanism called alternative splicing-coupled NMD (AS-NMD), or unproductive splicing [3, 4, 5]. This mechanism is particularly prominent among RNA-binding proteins (RBPs), which often engage in autoregulatory feedback loops by interacting with their own pre-mRNAs and promoting alternative splicing events that generate PTC-containing transcript isoforms [6].

NMD exhibits a dual, context-dependent role in cancer, as it can both suppress and promote tumor progression [2, 7, 8, 9]. In general, it acts as a protective mechanism by degrading aberrant mRNAs, including those derived from mutated tumor-associated alleles and dominant-negative variants [10, 11, 12, 13]. Consequently, reduced NMD activity leads to the accumulation of transcripts that contribute to oncogenesis, as reported in several cancer types, including pancreatic adenosquamous carcinoma, lung adenocarcinoma, and hepatocellular carcinoma [14, 15, 15, 16, 17, 18]. Conversely, excessive NMD activity can also be detrimental, as it can downregulate tumor suppressor genes, as observed in colorectal cancers with microsatellite instability [19].

Mutations in splicing factors are well-established drivers of cancer, particularly in hematological malignancies, where recurrent mutations in core spliceosomal components alter pre-mRNA processing and contribute to oncogenesis. For instance, mutations in SF3B1 drive aberrant inclusion of a poison exon in *BRD9*, whose suppression promotes cell transformation [20], and also induce mis-splicing of MAP3K7, leading to hyperactivation of nuclear factor-κB (NF-κB) signaling [21]. Mutations in SRSF2 lead to aberrant splicing of *EZH2* that triggers nonsense-mediated decay, which, in turn, results in impaired hematopoietic differentiation [22]. In addition to global changes in NMD activity and mutations in splicing factor genes, aberrant expression of individual RBPs, more frequently upregulation than downregulation, represents a common hallmark of cancer that can drive tumor proliferation, metastasis, and chemoresistance [23, 24, 25]. For example, multifunctional nuclear protein RBM39 is often overexpressed in cancers and functions as a key splicing factor that promotes the development of various malignancies, including acute myeloid leukemia and multiple myeloma [26]. Another example is the splicing factor PTBP1, which is frequently upregulated across cancer types and promotes tumor cell proliferation, migration, and invasion, in part through the regulation of oncogenic alternative splicing (AS) programs [27, 28]. Conversely, the loss of the multifunctional protein RBM47 contributes to the acquisition of metastatic traits that confer a selective advantage of tumor cells in breast cancer pathology [29]. Similarly, QKI, an RBP commonly downregulated in multiple cancer types, represses oncogenic alternative splicing events and acts as a tumor suppressor by preventing aberrant activation of the Notch signaling pathway [30]. The depletion of RBFOX2, which globally controls autoregulation in RBP networks [31], promotes cell migration and invasion in pancreatic cancer cells acting on alternative splicing in multiple targets [32].

Beyond alterations in the expression levels of specific RBPs, disruptions in regulatory modules such as auto- and cross-regulatory feedback loops substantially contribute to cancer pathology [33]. In breast and lung cancers, reduced inclusion of TRA2β poison exons leads to elevated TRA2β protein levels, thereby promoting cancer cell proliferation [34]. In multiple cancer types, skipping of a poison exon in SRSF6 increases its expression, which promotes tumor proliferation and evasion of the hypoxic stress [35]. SRSF3 suppresses the expression of DHX9, a key player in Ewing sarcoma, by promoting increased inclusion of its poison exon, thereby contributing to disease progression [36]. Regulatory disruptions in cancer are frequently associated with mutations in splicing factors or altered RBP expression levels, although the precise mechanisms driving most of these abnormalities are not yet fully understood [33]. Some of these effects may be mediated by unproductive splicing, as disruption of the autoregulation of a single RBP can affect the expression of others, thereby perturbing the broader post-transcriptional regulatory network.

Several studies have characterized the landscape of unproductive splicing in both health and disease. A recent comprehensive study integrating multiple molecular assays reported a three-fold increase in unproductive splicing compared with the existing estimates and suggested that genetic variants broadly impact gene expression through unproductive splicing [3]. An independent pan-cancer analysis of splice junctions identified numerous previously unannotated, tumor-specific unproductive transcripts that were positively associated with tumor stemness and unfavorable clinical outcomes [37]. Another study reported on developmentally regulated unproductive splicing events that are specific to the brain and are often involved in regulating genes implicated in neurodevelopmental disorders [38]. All these studies point to the fact that the repertoire of cancer-associated unproductive splicing events extends far beyond those documented in the existing transcriptomic catalogs, and that its prevalence across cancer types remains incompletely characterized.

Motivated by these findings, we undertook an independent effort to characterize the prevalence of unproductive splicing across cancer cohorts, with a particular focus on its regulation. To this end, we integrated transcriptomic data from The Cancer Genome Atlas (TCGA) with large-scale RBP perturbation datasets to investigate the regulatory dimension associated with unproductive splicing. We observed numerous, potentially hundreds, of cancer-associated unproductive splicing events, characterized their recurrence across multiple cancer types, and described their associations with patient survival. Our analysis confirmed frequent upregulation of RBPs in cancer, potentially mediated by altered unproductive splicing, and demonstrated that RBPs form a densely interconnected coexpression subnetwork comprising modules associated with different aspects of splicing regulation.

To identify cancer-associated unproductive splicing events, we performed knockdown (KD) experiments followed by RNA-seq under NMD active and inhibited conditions for six splicing regulators, PTBP1, ILF2, HNRNPU, RBFOX2, QKI, and SRSF3, representing different modules of the coexpression network. Our findings point to a subset of cancer-associated genes, represented by *FKBP14* and *SAT1*, that respond to perturbations of multiple RBPs. This analysis reveals a considerable complexity of unproductive splicing networks, in which some targets are co-regulated by numerous RBPs from distinct regulatory modules, exhibiting an organization markedly distinct from that of transcriptional regulatory networks. It offers a novel perspective on cancer pathology, suggesting that it may arise from multiple independent disruptions in the regulatory network as a whole rather than alterations in individual RBPs. Collectively, these findings provide substantial new insights into the role of unproductive splicing in cancer.

## Methods

### Cell cultures, transfections and treatments

Human PC3 prostate adenocarcinoma cells were maintained in Dulbecco’s modified Eagle’s medium/Nutrient Mixture F-12 with 10% v/v fetal bovine serum (FBS), 1% GlutaMAX (Thermo Fisher Scientific), 0.05 mg/ml streptomycin and 50 units/ml penicillin (all products from Thermo Fisher Scientific) at 37°C in 5% CO_2_. Cells were plated at a density of 100,000 cells per well in a 12-well plate. After collecting the cells, they were divided into two groups: half for RNA isolation and subsequent sequencing, the other half for western blotting (Figure S16).

Synthesis of siRNAs was carried out by Syntol JSC (Moscow, Russia). The sequences of used siRNAs are listed in Table S1. siRNAs in concentration of 50nM treatment was performed using Lipofectamine RNAiMAX (Invitrogen) in accordance with the manufacturer’s protocol on 50–70% confluent cells. Cells were harvested after 48h of treatment. To inactivate NMD, cycloheximide (CHX) was added to the cells 3h before harvest giving a final concentration of 300 µg/ml in the growth medium. Experiments were made in at least five independent biological replicates.

### RNA purification and cDNA synthesis

Total RNA was isolated by PureLink RNA Mini Kit (Invitrogen) for RNA-seq and by a guanidinium thiocyanate-phenol-chloroform method using ExtractRNA Reagent (Evrogene) in accordance with the manufacturer’s protocol for qPCR. One microgram of total RNA was first subjected to RNase-free DNase I digestion (Thermo Fisher Scientific) at 37°C for 30 min to remove contaminating genomic DNA. Next, 500 ng of total RNA were used for complementary DNA (cDNA) synthesis using Magnus First Strand cDNA Synthesis Kit (Evrogene) for reverse transcription-quantitative PCR (RT-qPCR) to a final volume of 20 µl. cDNA was diluted 1:5 with nuclease-free water for quantitative PCR (qPCR) and endpoint PCR.

### Endpoint PCR and qPCR

qPCR reactions were performed in triplicates in a final volume of 12 µl in 96-well plates with 420 nM gene-specific primers and 2 µl of cDNA using 5XqPCRmix-HS SYBR reaction mix (Evrogen). Primers for PCR and qPCR are listed in Tables S2 and S3, respectively. A sample without reverse transcriptase enzyme was included as a control to verify the absence of genomic DNA contamination. Amplification of the targets was carried out on CFX96 Real-Time System (Bio-Rad), with the following parameters: 95°C for 5 min, followed by 39 cycles at 95°C for 20 s, 58°C for 20 s and 72°C for 20 s, ending at 72°C for 5 min. For each pair of primers in qPCR analysis, the primer efficiencies were estimated using a calibration curve. The expression of isoforms was calculated by the efficiency method with primers efficiency more than 90% in all cases.

Endpoint PCR was carried out under the following conditions: denaturing at 95°C for 3 min, 35 cycles of denaturing at 95°C for 30 s, annealing at 60°C for 30 s, and extension at 72°C for 30 s, followed by extension at 72°C for 5 min. The resulting products were analyzed on a 2% agarose gel stained with ethidium bromide and visualized using ChemiDoc XRS+ (Bio-Rad).

### Library preparation and RNA-seq

Illumina cDNA libraries were constructed using NEBNext Ultra II Directional RNA Library Prep Kit for Illumina (New England BioLabs) following the manufacturer’s protocol. Complementary DNA libraries were sequenced using the Novaseq 6000 (Illumina, San Diego, CA, USA) instrument in paired-end mode. RNA sequencing was performed in two biological replicates for each RBP knockdown condition, both with and without CHX treatment. In total, on average 46 million raw reads were obtained for each sample with a 150 bp read length. The results of RNA-seq have been deposited at Gene Expression Omnibus under the accession number GSE283991.

### Western blotting

Cell lysates were subjected to SDS–PAGE, and proteins were transferred to nitrocellulose membranes (Bio-Rad). Membranes were blocked in Tris-buffered saline (TBS, pH 7.4) containing 5% bovine serum albumin (BSA), washed three times in TBS and incubated with primary anti-RBP antibody (Table S4), or polyclonal mouse anti-glyceraldehyde phosphate dehydrogenase (GAPDH) [6C5] (Abcam, ab8245) antibodies overnight at 4°C (1:2000 dilution). Secondary horseradish peroxidase (HRP)-conjugated anti-rabbit IgG (H+L) (Thermo Fisher Scientific, G21234), or anti-mouse IgG (H+L) (Thermo Fisher Scientific, 62-6520) antibodies were used at 1:2000 dilution for 1 h at room temperature.

### Catalog of unproductive splicing events

Annotated splice isoforms were obtained from the ENSEMBL human genome annotation v108 [39] and Comprehensive Human Expressed Sequences (CHESS) database [40]. To identify previously unannotated, cancer-specific splice isoforms, transcripts were assembled for each TCGA sample using StringTie [41] with --conservative option, and the resulting GTF files were combined using the stringtie merge utility. Annotated and unannotated splice isoforms were analyzed together using the NMDj pipeline to detect unproductive splicing events and their characteristic introns, and to calculate splice junction-specific coefficients required for the NMD isoform fraction estimation [42].

### RNA-seq data

The poly(A)^+^ RNA-seq datasets from matched tumor and normal human tissues were obtained from The Cancer Genome Atlas (TCGA) consortium (Table S5) [43]. The poly(A)^+^ RNA-seq datasets from K562 and HepG2 cells subjected to RBP knockdowns (two bioreplicates each) were obtained from the ENCODE consortium [44]. The data were obtained in BAM format (alignments to the GRCh38 human genome assembly) and processed as described previously [45, 46]. Sample metadata and file accession identifiers used in this study are available in Supplementary Information [**?**]. The poly(A)^+^ RNA-seq datasets for siRNA-mediated individual knockdowns of 305 splicing-related protein-coding genes in HeLa cells [47] were retrieved from the BioStudies database under accession number E-MTAB-11202 in FASTQ format and aligned to the GRCh38 human genome assembly with GENCODE v43 annotation using STAR v2.7.8a [48] with default parameters. The poly(A)^+^ RNA-seq data obtained in this study from cells subjected to knockdown of 6 RBPs (GSE283991) were aligned using the same STAR workflow.

Gene counts for each dataset were calculated using the featureCounts utility v2.0.3 [49]. Transcript abundance was quantified for each dataset using Salmon utility v2.3.3 [50] in selective-alignment mode. Gene expression changes were quantified as log_2_ fold change (*LFC*) estimated using the DESeq2 v1.42.1 package [51], except for TCGA data, for which limma-voom v.3.66.0 was used [52, 53]. Expression changes were estimated separately for each comparison: between matched tumor and normal samples for TCGA data, between each RBP perturbation and its corresponding control in ENCODE and in the RNA-seq data generated in this study, and between each individual knockdown and shared set of control samples in the HeLa dataset. For the HeLa and ENCODE datasets only *LFC* estimates were used in downstream analyses.

### AS quantification

For the TCGA paired tumor–normal cohort, weighted split read counts were pooled across tumor and normal samples at three levels of analysis: across all samples in the TCGA dataset (pan-cancer level), across samples within each cancer cohort (cohort level), and across replicates for each individual tumor–normal pair (sample level). At each level, Ψ values were calculated separately for tumor (Ψ*_T_*) and normal (Ψ*_N_*) samples, and splicing changes were quantified as ΔΨ = Ψ*_T_* − Ψ*_N_*.

The responses of cellular transcriptomes to RBP perturbations were assessed for the K562, HepG2, and HeLa cell lines. For the HeLa cell knockdown dataset, split read support from seven shared control samples was averaged to obtain a single reference estimate for each splicing event. Weighted read counts were then pooled across biological replicates for each RBP perturbation within each cell line. Splicing changes were calculated as ΔΨ = Ψ*_P_* − Ψ*_C_*, where *P* and *C* denote the perturbed and control conditions, respectively. When the same RBP perturbation was available across multiple cell lines, only the cell line exhibiting the largest absolute ΔΨ for each splicing event was retained for subsequent analyses, excluding cases when significant ΔΨ values had opposite signs.

In all datasets, splicing events were excluded if the group-level denominator, *a* + *b*, was less than or equal to 15 split reads in either comparison group, thereby restricting downstream analyses to events with sufficient read support.

### Statistical significance of splicing changes

To estimate the statistical significance of splicing changes between two conditions (referred to as condition 1 and condition 2), we used the following model. Each event *i* = 1. . .*N* with the splicing rate Ψ*_i_*, *_j_* in the condition *j* = 1, 2 was characterized by weighted short read counts in the numerator (*k_i_*, *_j_*) and the denominator (*n_i_*, *_j_*) of the Ψ ratio. To obtain Ψ*_i_*, *_j_* estimates, we maximized the likelihood to observe *k_i_*, *_j_* and *n_i_*, *_j_* under the beta-binomial model with parameters α*_i_*, *_j_* and β*_i_*, *_j_*, where α*_i_*, *_j_* = Ψ*_i_*, *_j_*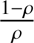 , β*_i_*, *_j_* = 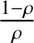, and ρ is a common parameter that controls overdispersion. For each event, the null hypothesis *H*_0_ : ΔΨ*_i_* = Ψ*_i_*_,2_ − Ψ*_i_*_,1_ = 0 was tested against a two-tailed alternative using the likelihood ratio with approximate *P*-values calculated from χ^2^ distribution with one degree of freedom, followed by Benjamini–Hochberg correction for multiple hypothesis testing.

### Recurrent splicing events across cancer cohorts

To identify unproductive splicing events exhibiting recurrent concordant changes in gene expression (*LFC*) and NMD isoform fraction (ΔΨ) across multiple cancer cohorts, we tested whether the frequency of such changes exceeded that expected by chance alone. Within a given cohort, an event was considered concordant if it satisfied stringent thresholds to exclude minor variations (*LFC* > 0.2 and ΔΨ < −0.01 for upregulated genes; *LFC* < −0.2 and ΔΨ > 0.01 for downregulated genes). For each event, the observed number of cohorts showing concordant changes was evaluated against the background probability of concordance estimated from 1000 random permutations of ΔΨ values breaking their association with *LFC*. Statistical significance was assessed using a one-sided binomial test, followed by Benjamini–Hochberg correction for multiple testing. The effect size for each unproductive splicing event was defined as the difference between the observed and expected fractions of the cohorts showing concordant changes. This analysis was conducted separately for up- and down-regulated genes.

### Clinical relevance and survival analysis

To assess the clinical relevance of concordant splicing alterations, we performed a systematic survival analysis across TCGA samples. The analysis was restricted to unproductive splicing events quantified in at least 200 clinical samples with non-zero ΔΨ values and defined sample-specific *LFC* values.

Survival analysis was performed at the level of individual samples. Within each sample, an event was classified as concordant or non-concordant using the same criteria as in the recurrence analysis. Samples meeting these criteria were assigned to the concordant group, while all others formed the non-concordant reference group. Within each subset overall survival distributions of each unproductive splicing event were compared between the concordant and non-concordant groups using a two-sided log-rank test, requiring at least 10 patients per group. To account for multiple testing, log-rank *P*-values were adjusted using the Benjamini–Hochberg false discovery rate (FDR) procedure, and splicing events with *FDR* < 0.05 were considered statistically significant. The hazard ratio (*HR*) of the concordant group relative to the non-concordant reference was estimated using a Cox proportional hazards model. The analysis was performed separately for upregulated and downregulated gene subsets.

### Gene network construction

To reconstruct gene co-expression networks, *LFC* values of 17908 protein-coding genes in 752 RBP perturbation experiments were scaled to have zero mean and standard deviation equal to one in each experiment. Next, random samples of 330 core RBPs with available *LFC* and 330 genes without annotated RNA-binding function (non-RBPs) [25] matched with RBPs by the average expression level were selected (Figure S11). *LFC* values of these 660 genes were subsequently standardized for each gene across experiments before computing the empirical covariance matrix as in [54]. Sparse inverse covariance matrices were estimated using the graphical lasso algorithm with an *L*_1_-penalty and coordinate descent optimization, as implemented in scikit-learn v1.4.1.post1 [55, 56]. The range of regularization parameters was set to [0.35, 0.65] with equal steps of 0.05. Partial correlations ρ*_ij_* were computed from the elements *p_ij_* of the estimated inverse covariance matrix as 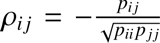. Node degree and eigenvector centrality were computed using NetworkX v3.4.2 with absolute partial correlations used as weights for eigenvector centrality. The same network construction and analysis procedure was then applied separately to all of the core RBPs with available *LFC* values (*n* = 349). Communities were identified using the Louvain method optimizing weighted modularity score, with edge weights defined as the absolute values of partial correlations.

To reconstruct composite expression-splicing networks among RBPs, we estimated transcript abundances of annotated NMD-target and protein-coding transcripts using Salmon v2.3.3 [50]. For each gene, aggregated Ψ was calculated as the summed abundance of annotated NMD-target transcripts divided by the combined abundance of NMD-target and protein-coding transcripts. Changes in aggregated Ψ relative to the corresponding controls (ΔΨ) were combined with *LFC* values to construct a joint feature matrix. *LFC* and ΔΨ were standardized separately, first across genes within each experiment and then across experiments for each gene. The empirical covariance matrix of the combined features was then used to estimate a sparse inverse covariance matrix using graphical lasso, as described above. Regularization parameters of [0.1, 0.3] with equal steps of 0.05 were evaluated.

### Functional characterization of RBP network communities

Functional characterization of the communities obtained by Louvain clustering of the partial-correlation matrix of RBP–RBP interactions was performed using over-representation analysis (ORA; Enrichr [57, 58], GO Biological Process 2023 library [59]) implemented in the GSEApy Python package v.1.2.1 [60]. Terms significant after Benjamini–Hochberg false discovery rate (FDR) correction (q ¡ 0.05) were retained. To reduce hierarchical redundancy among enriched GO terms, significant terms from all modules were sorted by their most significant (lowest) FDR across modules and grouped by a greedy clustering procedure. Starting with the most significant term, each subsequent term was assigned to an existing cluster if the Jaccard similarity between its full annotated gene set (from the same GO library) and the gene set of the cluster representative exceeded 0.5; otherwise, it was determined as the representative of a new cluster. For each module–cluster pair, the highest − log_10_(FDR) among the cluster members of the corresponding module was used as the significance measure. A cluster was considered module-specific if its row-wise z-score (normalized across all the modules) was greater than 1 in one module and less or equal to 0 in all other modules.

### RBP binding-site enrichment

RBP binding peaks were obtained from the POSTAR3 database in BED format [61]. Additional dataset for ILF2 binding intervals were obtained from GSE225951 [62] and processed as described earlier [45].

### Paralog identification

To compile a comprehensive list of paralogous human genes, we queried the Ensembl v108 gene annotation using the Ensembl REST API (/homology/id/ endpoint), restricting the analysis to human–human homologies. Gene pairs were retained if their pairwise sequence identity exceeded 40%, excluding self-homologies.

## Results

### Landscape of unproductive splicing in cancer

Leveraging RNA-seq data from The Cancer Genome Atlas (TCGA), we analyzed fourteen cancer cohorts comprising at least 20 matched tumor and normal samples. Given that a large fraction of unproductive transcripts remain unannotated [3, 37, 38], we compiled a catalog of unproductive splicing events integrating the existing transcript annotations with *de novo* transcript models from these datasets. We distinguished four main types of unproductive splicing events, referred to as simple events: skipped exons, alternative 5’- and 3’-splice sites (A5SS and A3SS, respectively), and intron retention (IR). Skipped exons were further subdivided into poison exons (PE), which trigger NMD upon inclusion, and essential exons (EE), which trigger

NMD upon skipping. All other splicing event types were classified as complex. Accordingly, our catalog consisted of annotated and novel unproductive splicing events on one hand, and simple and complex events on the other.

In total, approximately 55,000 unproductive splicing events were characterized, the majority of which were novel (Figure 1A). Among annotated simple events, approximately 58% were cassette exons (PE and EE), followed by 36% involving alternative splice sites (A5SS and A3SS) and 6% corresponding to intron retention (Figure 1B). Novel simple events exhibited substantially higher proportions of alternative splice sites (51%) and intron retention cases (28%), consistent in magnitude with figures reported earlier [42]. Each event was characterized by the Ψ (percent-spliced-in, PSI) metric. For consistency, Ψ was always defined with respect to the NMD isoform; thus, higher Ψ values always indicate greater abundance of transcripts targeted by NMD, as in [45]. Changes in unproductive splicing were quantified using the ΔΨ metric, where positive values indicate a higher proportion of NMD isoforms in cancer samples than in matched normal tissues. The corresponding changes in gene expression levels were quantified as the log 2 fold change (*LFC*) between cancer and normal samples.

**Figure 1:**
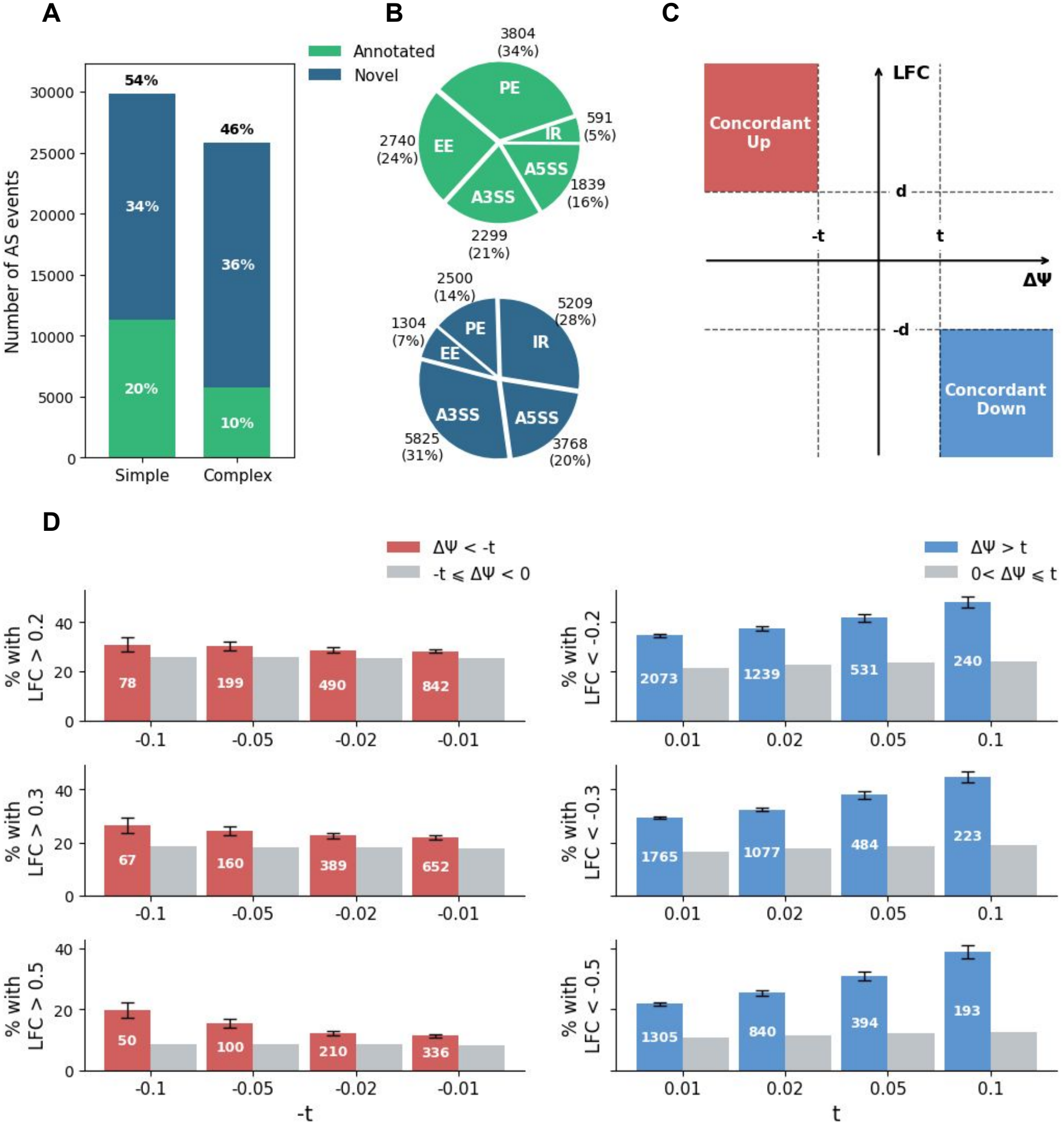
The landscape of unproductive splicing events and their association with gene expression in cancer. **(A)** Proportions of simple and complex AS-NMD events. **(B)** Event-type distributions among annotated and novel simple AS-NMD events. **(C)** Schematic definitions of the concordant changes in unproductive splicing and gene expression (*t* and *d* denote variable thresholds for ΔΨ and *LFC*, respectively). **(D)** Proportions of concordant unproductive splicing events leading to upregulation and downregulation of the gene vs. the respective proportions in the control group, at variable splicing (*t*) and gene expression (*d*) thresholds. Whiskers denote standard errors. **(D)** Proportions of events with opposing directions of ΔΨ and *LFC* with |*LFC*| exceeding the indicated threshold, compared between events with |ΔΨ| > *t* and those with 0 < |ΔΨ| ≤ *t*. Events in the former group that exceed the *LFC* threshold are concordant.

Splicing changes were analyzed at three hierarchical levels: a pan-cancer level in which all samples across cohorts were pooled, a cohort-level analysis in which samples within each cohort were pooled, and sample-level analysis in which ΔΨ was computed for each matched cancer–normal sample pair. Although the first two approaches do not account for inter-cancer or inter-sample heterogeneity, they nevertheless provide conservative estimates of splicing changes, as only consistent shifts in splice isoform proportions across all pooled samples yield substantial Δ Ψ values.

Next, we applied thresholds, *t* > 0 and *d* > 0, to ΔΨ and *LFC*, respectively, to identify associations indicative of unproductive splicing, expecting that events with ΔΨ > *t* would show a higher proportion of cases with *LFC* < −*d* compared to events with ΔΨ ≤ *t*, while events with ΔΨ < −*t* would show a higher proportion of cases with *LFC* > *d* compared to events with ΔΨ ≥ −*t*. Accordingly, events satisfying |ΔΨ| > *t*, |*LFC*| > *d*, and ΔΨ·*LFC* < 0 were termed concordant (Figure 1C). To assess the strength of these associations, we used the difference-of-proportion *z*-test and the corresponding log odds ratios (*LOR*) at all three levels of analysis.

Indeed, the difference in the proportion of events with log *FC* > *d* between events with ΔΨ < −*t* and those with −*t* ≤ ΔΨ < 0, as well as the difference in the proportion of events with log *FC* < −*d* between events with ΔΨ > *t* and those with 0 < ΔΨ ≤ *t*, both increased as *t* and *d* increased. This pattern was observed in the pan-cancer analysis (Figure 1D), in individual cohort analyses (Figure S1), and in sample-level analysis (Figure S2), indicating that unproductive splicing may be altered in hundreds of genes. Different cancer types displayed varying degrees of this association, which strengthened as the ΔΨ cutoff became more stringent, with positive and negative ΔΨ values showing slightly different patterns. The same enrichment was observed when considering only simple events (Figure S3A) or only annotated events (Figure S3B). This trend remained unchanged when different statistical significance thresholds for ΔΨ were applied (Figure S4).

### Recurrence and clinical significance

We next focused on unproductive splicing events that are recurrently altered across multiple cancer types. For each event, we compared the fraction of cancer cohorts in which it was concordant to the respective fraction that was expected by chance alone, estimated by random permutation of the (*LFC*, ΔΨ) pairs to disrupt their association. Numerous events, including a substantial proportion of cancer-associated events, showed recurrent dysregulation across cancer types (Figure 2A). These included a previously unannotated intron retention event in *TYMS*, a frequently overexpressed oncogene that encodes thymidylate synthase and is implicated in promoting cell proliferation, tumor invasion, and chemoresistance [63, 64, 65]. This event was consistently upregulated in 12 of 14 cancer cohorts, causing the appearance of a PTC in an evolutionary conserved region within the intron between exons 3 and 4 (Figure 2B). Another example was an annotated essential exon in the *PTS* gene, encoding 6-pyruvoyltetrahydropterin synthase, which recently emerged as a promising biomarker in lung adenocarcinoma (LUAD) and colorectal cancer [66]. Skipping of this exon in 10 out of 14 cancer types, including lung cancers, was accompanied by a substantial increase in *PTS* expression (Figure S5).

**Figure 2:**
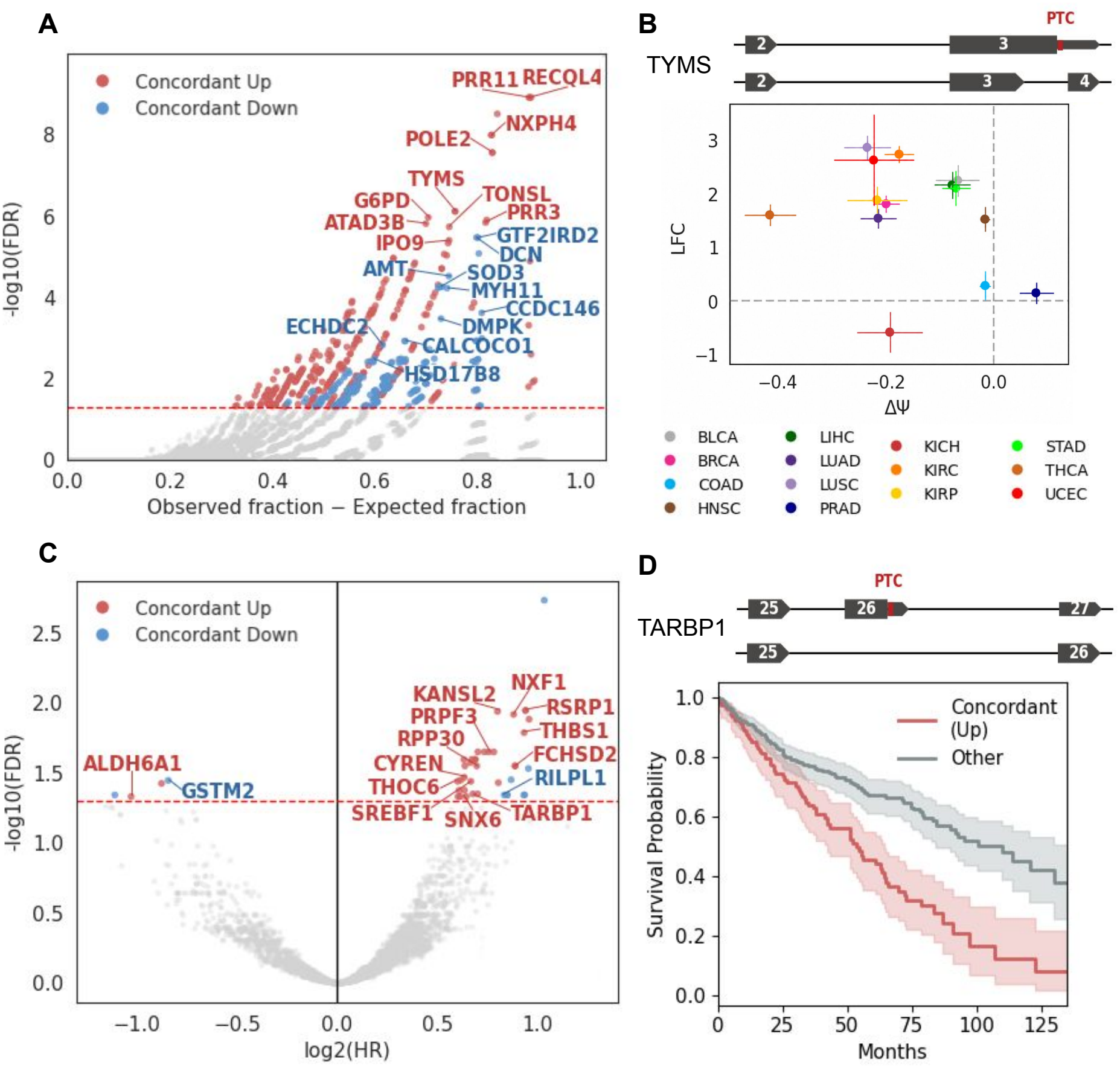
Recurrence and clinical significance of unproductive splicing events. **(A)** Recurrence, defined as the proportion of cohorts in which the event is concordant minus the expected proportion (x-axis) vs. statistical significance defined as negative log_10_ of *P*-value. **(B)** Recurrent concordant changes in unannotated *TYMS* intron retention event (upper panel) across cancer cohorts. The scatter plot shows cohort-level ΔΨ and *LFC*, with each point representing the corresponding within-cohort medians and error bars indicating standard errors. **(C)** Association of concordant changes in unproductive splicing and gene expression with patient survival. **(D)** Kaplan–Meier curves compare patients with concordant upregulation changes for the *TARBP1* poison exon inclusion event (*LFC* > 0.2 and ΔΨ < −0.01) with all other patients. Shaded areas represent 95In panels A and C, each point represents an unproductive splicing event, grey points show events with *FDR* < 0.05, points labeled with gene names denote novel events. The schematics at the top of panels B and D show the corresponding NMD and protein-coding isoforms.

We next asked whether concordant changes were associated with patient survival. To address this, for each unproductive splicing event, we compared patient survival between pairs of samples showing concordant changes and the remaining sample pairs (Figure 2C). Significant differences were observed for 42 events. One such event was a cryptic poison exon in *TARBP1*, a gene whose overexpression has been strongly associated with tumor growth and poor prognosis in hepatocellular carcinoma (HCC) [67]. Notably, this event is annotated only in TAGENE, an extended version of GENCODE that incorporates long-read transcriptome sequencing data [68]. oncordant upregulation of the unproductive isoform was strongly associated with poor prognosis, with nearly 50% drop of the median survival rate (Figure 2D). To exclude the possibility that this association was driven solely by reduced gene expression or increased exon inclusion, we repeated the analysis by stratifying samples into four groups based on positive or negative *LFC* and ΔΨ values. This analysis revealed a specific reduction in survival associated with concordant upregulation of the unproductive isoform (Figure S6).

Other examples include an A3SS event in *USP39*, a ubiquitin-specific protease that plays an essential role in pre-mRNA splicing and is overexpressed in many tumors [69], and a poison exon in the *SNRNP70* gene, which encodes a core component of U1 snRNP and has been implicated in tumor progression across multiple cancer types, including HCC [70]. In both genes, concordant upregulation of the unproductive isoform was strongly associated with poor prognosis, with median survival again reduced by nearly twofold (Figure S7). Notably, the clinical significance of these genes and their associations with poor prognosis have been documented previously, although not in the context of unproductive splicing [71, 70]. Among the other clinically significant events, many had not been previously annotated (Figure S8).

### RBPs form a highly interconnected regulatory subnetwork

Given previous reports that RBPs are predominantly upregulated across a wide range of tumour types, we asked whether this phenomenon could be explained by pathological alterations in unproductive splicing [23, 25]. To address this, we examined a set of 356 core RBPs defined in [44] and compared their median expression levels and splicing rates across cancer cohorts with those of genes lacking annotated RNA-binding functions.

Remarkably, the median expression levels of RBPs were strongly shifted towards elevated expression in cancer, with almost three quarters of RBPs showing positive median *LFC* values, whereas genes lacking annotated RNA-binding functions were approximately equally likely to be up- or downregulated (Figure 3A, left). At the same time, significantly altered unproductive splicing events in RBPs tended to have negative ΔΨ values, indicating a decrease in the fraction of NMD isoforms, whereas non-RBP genes exhibited predominantly positive changes (Figure 3A, middle). Concordant upregulation and reduction in the NMD isoform fraction were observed for 22% of RBPs, compared with only 12% of non-RBPs (Figure 3A, right). These results align with previous observations that RBPs are more frequently upregulated than downregulated in cancer [23, 24, 25], and suggest that dysregulation of unproductive splicing may contribute to their elevated expression.

**Figure 3:**
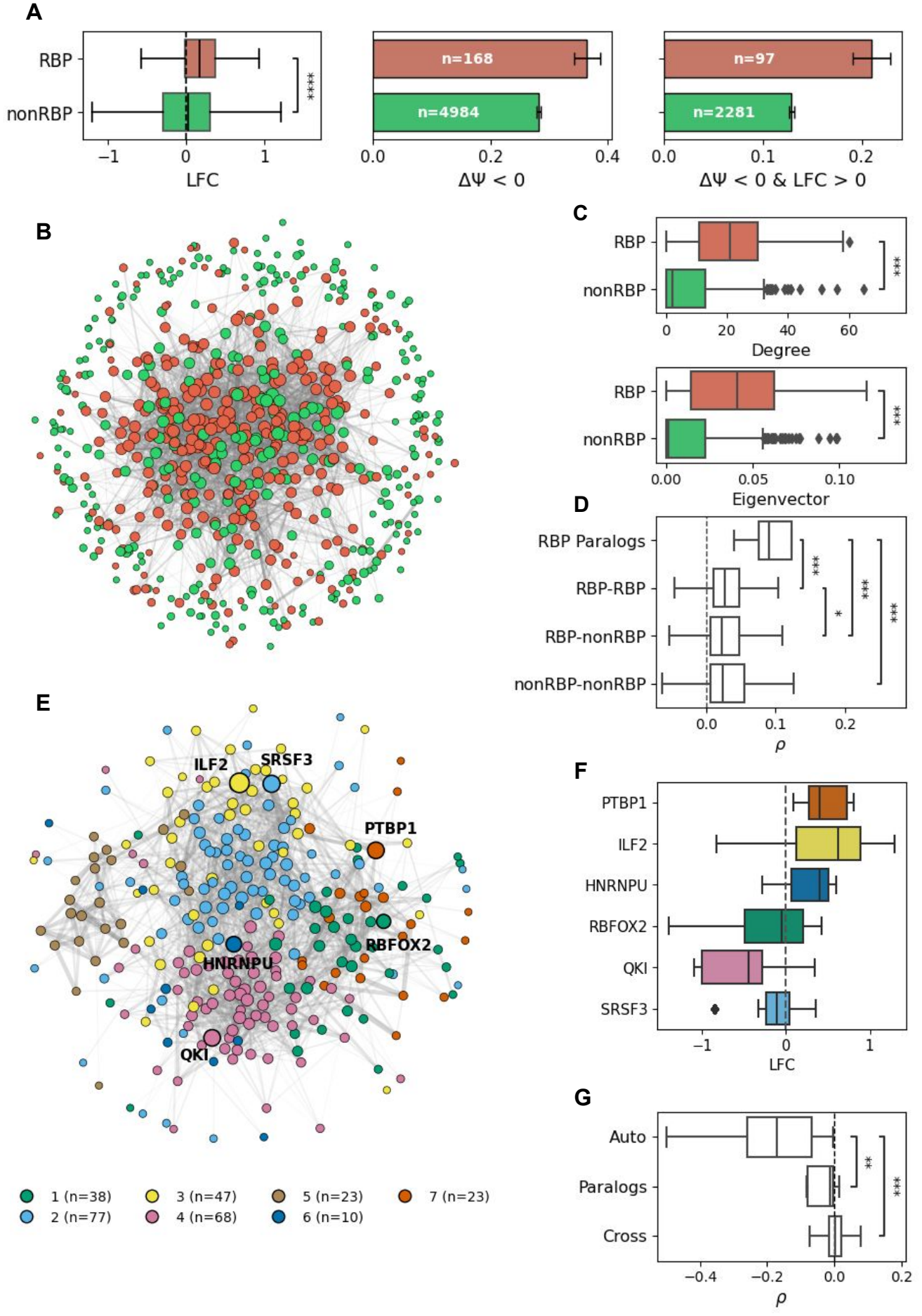
Expression, unproductive splicing and network organization of RBPs **(A)** Median *LFC* (left) and median significant ΔΨ (middle) across cancer cohorts for RBP and non-RBP genes matched by average expression. The proportion of genes with significant *LFC* > 0 and ΔΨ < 0 among RBP and non-RBP genes. **(B)** Co-expression network of 330 RBPs (red) and 330 non-RBPs (green). Bigger node size denotes nodes with higher degree. **(C)** Degree and eigenvector centrality of RBP and non-RBP nodes in the co-expression network. **(D)** Weights (partial correlations) of RBP–RBP, RBP–non-RBP, and non-RBP–non-RBP edges in co-expression network. RBP–RBP edges connecting paralogs are shown as a separate group. **(E)** Community structure (fast greedy) of the RBP-only co-expression network. Module 5 predominantly consists of RBPs involved in translation. **(F)** *LFC* of six representative RBPs across cancer cohorts. **(G)** Weights (partial correlations between *LFC* of an RBP and ΔΨ of an unproductive splicing event) of nodes in the composite splicing network. ‘Auto’ group includes edges between RBPs and their cognate unproductive splicing events; ‘Paralog’ group includes edges between RBPs and unproductive splicing events in paralogs; ‘Cross’ group includes edges between RBPs and unproductive splicing events in non-paralogous RBP genes.

To further investigate the nature of these coordinated changes, we constructed a co-expression network using data from the RBP perturbation assays and the Graphical Lasso (glasso) method [72]. This approach uses *L*_1_-regularized estimation of the inverse covariance matrix, enabling the identification of direct associations while accounting for associations arising through transitive relationships. The analysis included 330 RBPs expressed across all perturbation experiments and an equally sized random sample of non-RBP genes matched by average expression levels. Among these 660 genes, RBPs formed a highly connected subnetwork (Figure 3B), with RBP nodes exhibiting, on average, higher degree and eigenvector centrality (Figure 3C). Furthermore, partial correlations estimated from the inverse covariance matrix exhibited a marked shift towards positive values. This shift was more pronounced for RBP–RBP edges than for RBP–non-RBP edges and was the strongest among edges connecting paralogous RBPs (Figure 3D). These patterns remained consistent across a wide range of regularization parameter values (Figure S9).

When the analysis was restricted to a co-expression network comprising only RBP genes, stronger regularization progressively enhanced the modular structure of the network, revealing several well-defined communities (Figure 3E). Among these, genes involved in ribosome biogenesis and translational regulation formed a distinct co-expression cluster, whereas other communities showed consistent enrichment for genes involved in spliceosome function, splicing regulation, 3’-end processing, and other functional categories related to pre-mRNA processing (Figure S10A). To investigate how these communities differ in their functional associations within splicing-related genes, we selected GO terms that showed a positive enrichment *z*-score in one module and a negative enrichment *z*-score in all other modules (Figure S10B). We then selected six RBPs, one from each module, as representatives of the respective classes: PTBP1, a key factor in the replication stress response [73]; ILF2, a factor implicated in immune response, inflammation, and autoimmune diseases [74]; HNRNPU, a positive regulator of DNA-templated transcription [75]; RBFOX2, which is involved in 3’-end-mediated mRNA destabilization [76]; QKI, a factor involved in the regulation of miRNA-mediated gene silencing and limb morphogenesis [77, 78]; and SRSF3, which has a distinctive role in transcription termination and 3’-end processing [79].

These factors showed distinct expression alterations across cancer cohorts, with PTBP1, ILF2, and HNRNPU showing a general tendency towards upregulation, whereas RBFOX2, QKI, and SRSF3 were more frequently downregulated (Figure 3F). These patterns are consistent with previous studies reporting frequent upregulation of PTBP1, ILF2, and HNRNPU, where they have been implicated in tumor development, cell proliferation, cell-cycle regulation, and epithelial–mesenchymal transition [80, 74, 81]. Conversely, RBFOX2, QKI, and SRSF3 have generally been reported as downregulated in cancer, although both tumor-suppressive and oncogenic roles have been described for QKI and SRSF3, highlighting the context-dependent nature of their functions [32, 82, 83, 84, 85, 86, 87].

As a complementary approach, we reconstructed a composite splicing regulatory network incorporating both RBP expression levels and splicing rates of their unproductive transcript isoforms [54]. The network comprised 300 gene expression nodes and 300 splicing nodes, with all within-group edge weights set to zero. In such networks, connections between RBP expression nodes and their corresponding splicing nodes represent autoregulatory feedback loops, whereas connections to non-cognate splicing nodes capture cross-regulatory interactions. Partial correlations between log *FC* and ΔΨ for RBPs and their cognate splicing events were strongly negative, consistent with the prevalence of autoregulatory mechanisms controlling RBP expression (Figure 3G). A similar but less pronounced trend was observed for cross-regulatory interactions between paralogous RBPs, whereas interactions between non-paralogous RBPs exhibited both positive and negative partial correlations of smaller magnitude.

### Regulation of cancer-associated unproductive splicing events

Because NMD activity limits the quantitative assessment of NMD-sensitive isoforms, we performed shRNA-mediated knockdown (KD) of six selected RBPs—PTBP1, ILF2, HNRNPU, RBFOX2, QKI, and SRSF3—in human PC3 cells in the presence and absence of cycloheximide (CHX), a translation inhibitor that attenuates NMD activity. Knockdown efficiency was assessed at both the mRNA and protein levels using qPCR and Western blotting. Subsequently, RNA-seq experiments were performed to further investigate the regulation of unproductive splicing. KD experiments were conducted using two biological replicates. After correction for the batch effect arising from mycoplasma contamination, the replicates displayed consistent gene expression profiles (Figure S12). Accordingly, pooled Ψ and gene expression values were used in subsequent analyses.

NMD inhibition improved the detection of unproductive isoforms, with 9,192 (28.5%) meeting the minimum coverage threshold of 15 reads under CHX treatment, compared with 6,821 (21.1%) in the untreated condition. At the 5% *FDR*, the CHX treatment significantly altered unproductive isoform inclusion in 9,842 events relative to untreated controls, with 83.4% exhibiting increased inclusion. Among unproductive splicing events responding to at least one RBP knockdown under CHX treatment (|ΔΨ| > 0.01 and *FDR* < 0.05), 41.6% were annotated and 58.4% were simple events (Figure S13), compared with 30.5% and 53.6%, respectively, in the full catalog (Figure 1A).

We next compared the sets of unproductive splicing events significantly responding to RBP depletion (BH-adjusted *P* < 0.05) under CHX-treated and untreated conditions. For all six RBPs, the number of events meeting the effect-size criterion |ΔΨ| > 0.05 was higher under NMD inhibition than when NMD was intact (Figure 4A). Integration of these results with RBP footprinting data from the POSTAR3 database [61] revealed a modest but significant enrichment (8–10%) of potential RBP binding sites among unproductive splicing events significantly affected by perturbation of the corresponding RBP. This pattern was consistent across all regulators except ILF2 and was observed under both CHX-treated and untreated conditions. In what follows, we focused on the CHX-treated depletion experiments to investigate the extent of overlap between events responding to individual RBP perturbations.

**Figure 4:**
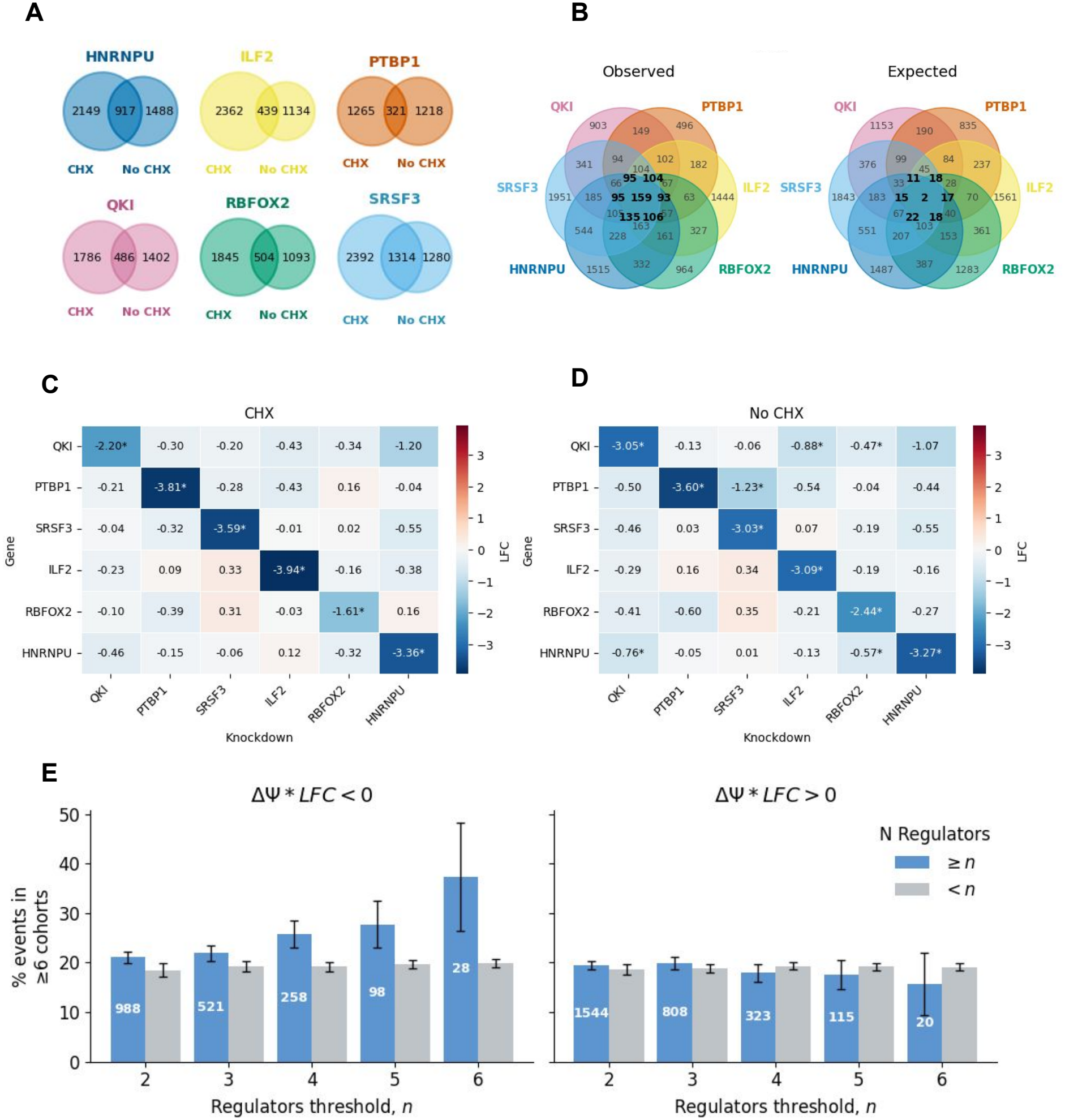
(A) Number of unproductive splicing events significantly altered in RBP knockdown experiments (BH-adjusted *P* < 0.05, ΔΨ < 0.05), with and without cycloheximide (CHX) treatment. RBP color code is as in Figure 3F. **(B)** Overlap between sets of significantly altered events (BH-adjusted *P* < 0.05) in RBP knockdown (KD) experiments performed under CHX treatment (left). The expected overlap between six random sets of the same size, averaged over 100 samples. **(C, D)** Cross-reactivity (*LFC*) of the six RBPs (y-axis) across the six KD experiments (x-axis), with (C) and without CHX (D). Changes with BH-adjusted *P* < 0.05 are marked with asterisks. **(E)** Proportions of events showing concordant (ΔΨ ∗ *LFC* < 0) or discordant (ΔΨ ∗ *LFC* > 0) changes in at least six cancer cohorts. For each threshold *n*, proportions were compared between events significantly responding to the KD of at least *n* RBPs (blue) vs. fewer than *n* RBPs (gray).

Among events meeting the significance threshold (*FDR* < 0.05), 10,616 responded to the depletion of at least two RBPs, including 177 shared across all six regulators (Figure 4B). The six-way intersection was substantially larger than expected by chance, as random sampling of six sets of equivalent sizes yielded a mean of only 2.4 shared events (*n* = 1, 000 randomizations; empirical BH-adjusted *P* ≈ 0.001. A substantial enrichment was also observed under untreated conditions (Figure S14). These findings point to a subset of unproductive splicing events that respond to perturbations of almost any RBP, since the KD targets were chosen from distinct co-regulatory modules.

To investigate potential cross-talk between RBP perturbations, we examined changes in the expression of all six regulators across the six KD experiments. As expected, the strongest effects were observed for cognate RBP–KD pairs (Figure 4C). However, several RBPs also exhibited reduced expression following the depletion of other RBPs, specifically under NMD-competent conditions (Figure 4D). The negative *LFC* values confirm positive cross-regulation, while greater prevalence of significant interactions under intact NMD suggests that some of them may be mediated by unproductive splicing. For example, QKI depletion also resulted in HNRNPU downregulation, SRSF3 depletion led to reduced PTBP1 expression, ILF2 depletion decreased QKI expression, and RBFOX2 depletion downregulated both HNRNPU and QKI.

We next examined whether unproductive splicing events that respond to perturbations of multiple RBPs exhibit greater recurrence across cancer cohorts. Specifically, we compared the proportions of events significantly (BH-adjusted *P* < 0.05) affected by the depletion of at least *n* RBPs versus fewer than *n* RBPs that also displayed concordant (ΔΨ ∗ *LFC* < 0) or discordant (ΔΨ ∗ *LFC* > 0) changes in at least six cancer cohorts (Figure 4E). The proportion of recurrently concordant events among those responsive to the depletion of ≥*n* RBPs increased with increasing *n* and differed significantly from that observed among events responsive to fewer than *n* RBPs. In contrast, the corresponding proportions of recurrently discordant events remained largely unchanged.

Targets for experimental validation were selected based on their association with cancer, significant responses to perturbations of multiple regulators, and recurrent concordance across cancer cohorts. Combined with additional *ad hoc* filtering and a literature search, these criteria led to the selection of two candidates, *FKBP14* and *SAT1*.

*FKBP14* encodes a member of the immunophilin (FKBP) protein family. Its overexpression has been reported in ovarian, cervical, and gastric cancers, where its knockdown suppresses cancer cell proliferation, migration, and invasion while promoting apoptosis and cell-cycle arrest [88, 89, 90]. *SAT1* encodes a rate-limiting enzyme in polyamine catabolism. In glioblastoma, *SAT1* overexpression is associated with poor outcome, whereas its depletion suppresses tumorigenesis and enhances radiosensitivity [91]. As a direct p53 target, *SAT1* also promotes ferroptosis, contributing to tumor suppression [92]. At the same time, in pancreatic cancer, *SAT1* induction by cancer-associated fibroblast-derived acetate supports tumor cell survival under acidic conditions and promotes tumor growth [93].

Our findings suggest that the unproductive splicing event in *FKBP14* responds significantly to perturbations of QKI, RBFOX2, PTBP1, and ILF2 and shows recurrent concordance across six cancer cohorts (HNSC, KICH, KIRC, KIRP, PRAD, and STAD). The corresponding event in *SAT1* responded significantly to perturbations of HNRNPU, PTBP1, ILF2, and SRSF3 and was concordant across eight cohorts (BRCA, KIRC, KIRP, LIHC, LUAD, LUSC, PRAD, and THCA). The direction of changes in both these targets was consistent with the direction of regulator dynamics in the cancer cohort for at least one RBP.

### Validation of cancer-associated unproductive splicing events

To validate the contribution of RBPs to the regulation of unproductive splicing in the selected targets, we performed the corresponding KD experiments in the human PC3 cells, with and without CHX treatment, followed by RT-qPCR with isoform-specific primers and evaluated splicing outcomes qualitatively with end-point PCR.

Our analysis showed that approximately 10% of *FKBP14* transcripts undergo NMD under CHX treatment (Figure 5A, left). The depletion of QKI, PTBP1, ILF2, RBFOX2, and HNRNPU resulted in pronounced changes in Ψ relative to the LUC1 siRNA control. The effects were strongest following QKI and PTBP1 depletion, with Ψ increasing by up to 30%, whereas ILF2, RBFOX2, and HNRNPU depletion produced more moderate increases of approximately 20% on average. Similar but less pronounced changes were also observed in the absence of CHX. SRSF3 depletion had no detectable effect on splicing. Endpoint PCR further supported these findings, showing accumulation of the NMD-sensitive isoform upon CHX treatment. To determine whether this effect was specific to PC3 cells, we repeated the experiments in A549 cells and observed substantial activation of the *FKBP14* poison exon upon QKI and PTBP1 inactivation (Figure S15).

**Figure 5:**
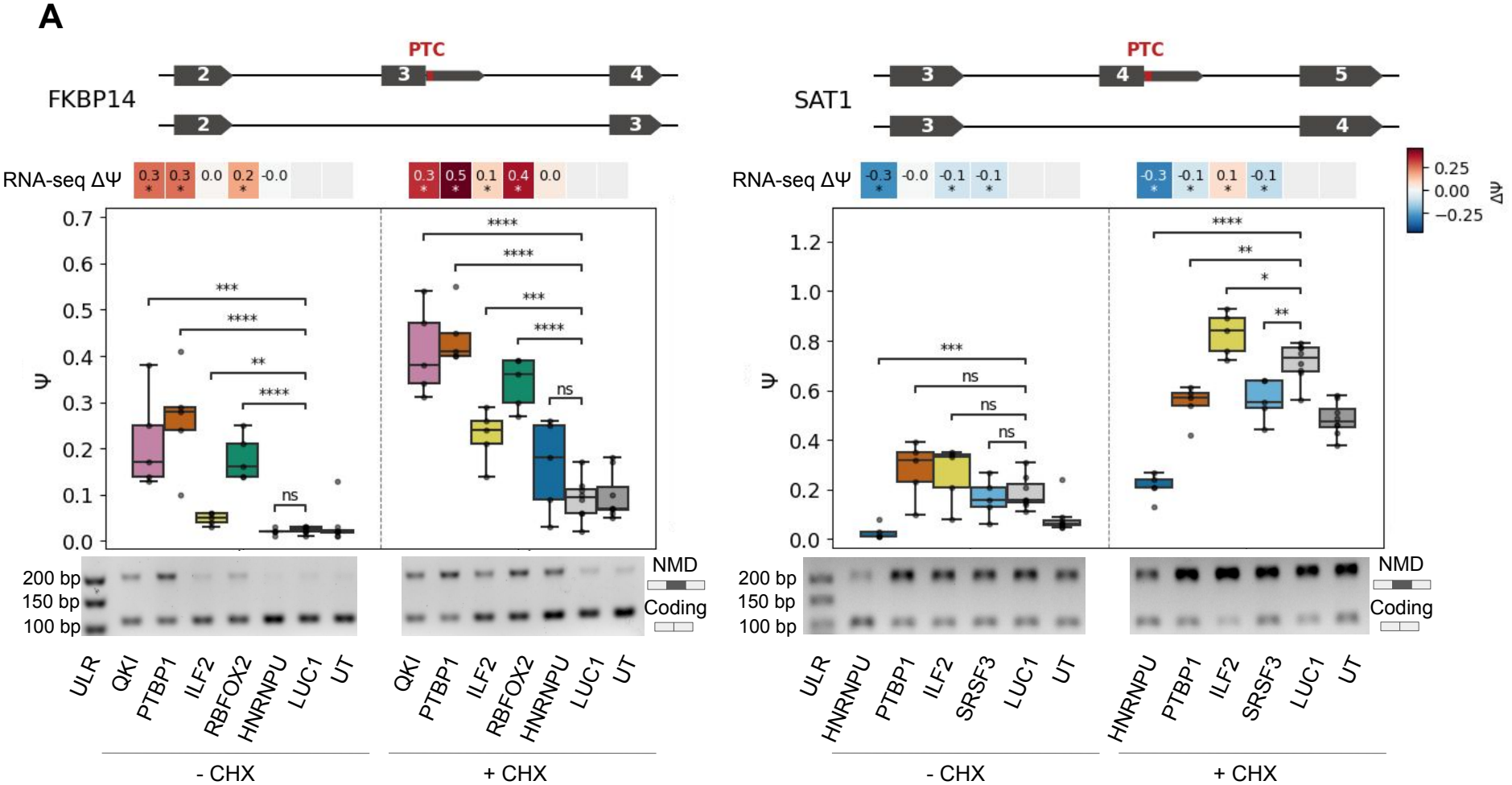
Experimental validation of RBP-mediated regulation of unproductive splicing events in (A) *FKBP14* and (B) *SAT1* genes. Both panels show gene ideograms with exon numbers and PTC positions marked in red, heatmaps of ΔΨ values estimated from RNA-seq data, box plot diagrams of Ψ values quantified by isoform-specific RT-qPCR and the corresponding endpoint RT-PCR results. Experiments were performed in PC3 cells under RBP knockdown and control conditions (siLUC1 for LUC1 siRNA control and UT for untreated cells) with (+CHX) and without (-CHX) cycloheximide treatment. ‘*’, ‘**’, ‘***’, and ns. denote statistically significant differences at the 5%, 1%, 0.1% significance levels, and non-significant differences respectively (two-sample t-test with equal variances).

Interestingly, *SAT1* exhibited a different response pattern, involving a different set of regulators (Figure 5A, right). In the absence of CHX, PTBP1 and ILF2 depletion resulted in modest, nonsignificant increases in Ψ of approximately 10%, whereas HNRNPU depletion significantly decreased Ψ and SRSF3 depletion had no detectable effect. Under CHX treatment, however, the effects differed markedly: ILF2 depletion significantly increased Ψ, while the depletion of HNRNPU, PTBP1, and SRSF3 significantly reduced it. Endpoint PCR revealed increased abundance of the NMD-sensitive transcript following CHX treatment, supporting its susceptibility to NMD-mediated degradation.

## Discussion

Our comprehensive analysis identified a large number of cancer-associated unproductive splicing events, most of which were absent from existing transcriptomic databases, consistent with findings from other studies [37, 94]. We demonstrated that cancers exhibit widespread and pronounced alterations in unproductive splicing patterns. Many of these signatures recur across multiple cancer types and have clinical relevance, as their dysregulation is associated with unfavorable prognoses. Aberrant splicing patterns in cancer are frequently linked to dysregulated expression of RBPs, particularly splicing factors that regulate splice site selection and alternative splicing decisions [95, 96, 97]. Notably, several studies have reported that RBPs are more frequently upregulated than downregulated in cancer, although the mechanisms underlying this bias remain poorly understood [23, 24, 25].

To investigate the origin of this bias, we leveraged the extensive collection of RBP perturbation experiments generated by the ENCODE Consortium [44] and other independent efforts [47] to construct a coexpression network encompassing both RBP and non-RBP genes. Although the exact network organization may be influenced by the specific cell lines used in perturbation experiments, our analysis revealed that the overall its architecture differed markedly from that commonly described for transcription factor networks, which are often characterized by a hierarchical organization with a small number of highly connected regulatory hubs or master regulators and a scale-free degree distribution [98]. Instead, RBPs formed a highly interconnected regulatory subnetwork with no clear hubs and a homogeneous distribution of connectivity across nodes characterized by predominantly positive correlations.

This emergent property of the regulatory architecture suggests that the collective network behavior can be explained by its high connectivity rather than the sum of independent effects, where small perturbations of one or more components can propagate through reciprocal regulation, leading to coordinated changes that result in a coordinated positive shift in RBPs expression. Importantly, the resulting changes in oncogene and tumor-suppressor expression can be indirect, as these genes do not necessarily have to be direct targets of the initially perturbed RBPs, but may instead lie downstream in the network or integrate regulatory inputs from multiple RBPs.

The origin of positive correlations among RBPs is itself an intriguing question. Our analysis of composite splicing networks revealed negative partial correlations between RBP expression levels and the relative abundance of their cognate NMD-targeted isoforms. This pattern is consistent with widespread autoregulation among RBPs, whereby their gene products promote unproductive splicing of their own transcripts to prevent excessive expression [99, 100, 101]. Disruption of these negative feedback loops through mutations affecting splice sites or other regulatory signals could consequently lead to upregulation of individual RBPs. However, given that many RBPs belong to paralogous families, such effects may propagate through the network, as evidenced by the negative partial correlations between RBP expression and the relative abundance of NMD-targeted isoforms of their paralogs.

All six RBPs examined in this study are implicated in cancer-associated alterations in RNA processing [102]. They comprise classical splicing regulators (PTBP1, RBFOX2, QKI, and SRSF3) and multifunctional RNA-binding proteins (ILF2 and HNRNPU). Although PTBP1 and HNRNPU both belong to the broader heterogeneous nuclear ribonucleoprotein (hnRNP) group, they are not closely related paralogs, while RBFOX2, QKI, ILF2, and SRSF3 belong to distinct protein families [103]. These proteins recognize different RNA sequence motifs and structural features and exhibit distinct regulatory functions. Among them, PTBP1 and SRSF3 are particularly well-characterized examples of splicing factors that undergo negative autoregulation through unproductive splicing [100, 104]. Despite distinct regulatory scopes and the absence of a well-established common set of directly regulated genes, their indirect target repertoires may partially overlap, as demonstrated by our analysis.

Depletion of all regulators except SRSF3 consistently increased poison exon inclusion in *FKBP14*, with more pronounced and statistically significant effects under CHX treatment. In contrast, under conditions of intact NMD, the *SAT1* poison exon showed a small, statistically insignificant increase in inclusion following PTBP1 and ILF2 depletion, whereas HNRNPU depletion resulted in significant exon skipping. Upon CHX treatment, the response to PTBP1 depletion was reversed, while the effects of HNRNPU, ILF2, and SRSF3 depletion increased in magnitude and became statistically significant. It is possible that the same gene may respond oppositely to RBP depletion under CHX-treated and untreated conditions, as the direction of the response may depend on the basal Ψ level, which can differ between NMD-inhibited and NMD-competent states. Notably, ILF2 and HNRNPU depletion produced codirected effects on the *FKBP14* poison exon but opposing effects on the *SAT1* poison exon.

Taken together, the results of this study suggest that disruption of post-transcriptional regulation in cancer may arise not only from alterations in individual RBPs but also from the cumulative effects of multiple independent perturbations affecting numerous components of the RBP regulatory network. Importantly, such perturbations need not be restricted to mutations in RBP-coding sequences but may also involve alterations in splice sites and other cis-regulatory elements. Such mutations disrupting individual autoregulatory feedback loops could propagate through a highly interconnected regulatory network causing disruption of unproductive splicing and reduced production of NMD-sensitive isoforms in other factors, ultimately producing widespread upregulation of RBPs. Thus, cancer may be viewed as a compendium of convergent pathological phenotypes emerging from diverse genetic and regulatory perturbations, with widespread disruption of unproductive splicing representing one of the mechanisms underlying this convergence.

## Author Contributions

D.P. designed the study; E.Ch., D.P., and L.Z. performed data analysis; A.K. and D.S. performed experimental validation; E.Ch. and D.P. wrote the first draft; all authors edited the final version of the manuscript.

