## Supplemental Information for "Deep Connectivity of Unproductive Splicing Networks Shapes Gene Expression in Cancer"

[*]e-mail: pervouchine@gmail.com; tel/fax +7 (916) 220 69 99

### List of Figures

| | | |
|---|---|---|
| S1 | Unproductive splicing and gene expression at the cohort level. | 4 |
| S2 | Unproductive splicing and gene expression at the sample level. | 5 |
| S3 | Concodance in simple and annotated unproductive splicing events. | 6 |
| S4 | Proportions of concordant events at different adjusted $P$-value thresholds. | 7 |
| S5 | Recurrent concordant changes in *PTS*. | 8 |
| S6 | Kaplan–Meier analysis for *TARBP1* poison exon including four patients groups. | 9 |
| S7 | Survival analysis por patients with dysregulation in USP39 and SNRNP70. | 10 |
| S8 | Unannotated unproductive splicing events associated with survival. | 11 |
| S9 | Degree and eigenvector centrality in co-expression networks. | 12 |
| S10 | Shared and module-specific functional annotations of network communities. | 13 |
| S11 | Matching RBPs and non-RBPs for co-expression network construction | 14 |
| S12 | Replicate consistency of expression profiles after batch-effect correction | 15 |
| S13 | Proportions of simple and complex unproductive splicing events responding to at least one RBP knockdown under CHX treatment. | 16 |
| S14 | Six-way intersection without CHX treatment. | 17 |
| S15 | RBP-mediated regulation of unproductive splicing in *FKBP14* in A549 cells. | 18 |
| S16 | Validation of six RBP knockdowns by Western-blotting and RT-qPCR. | 19 |

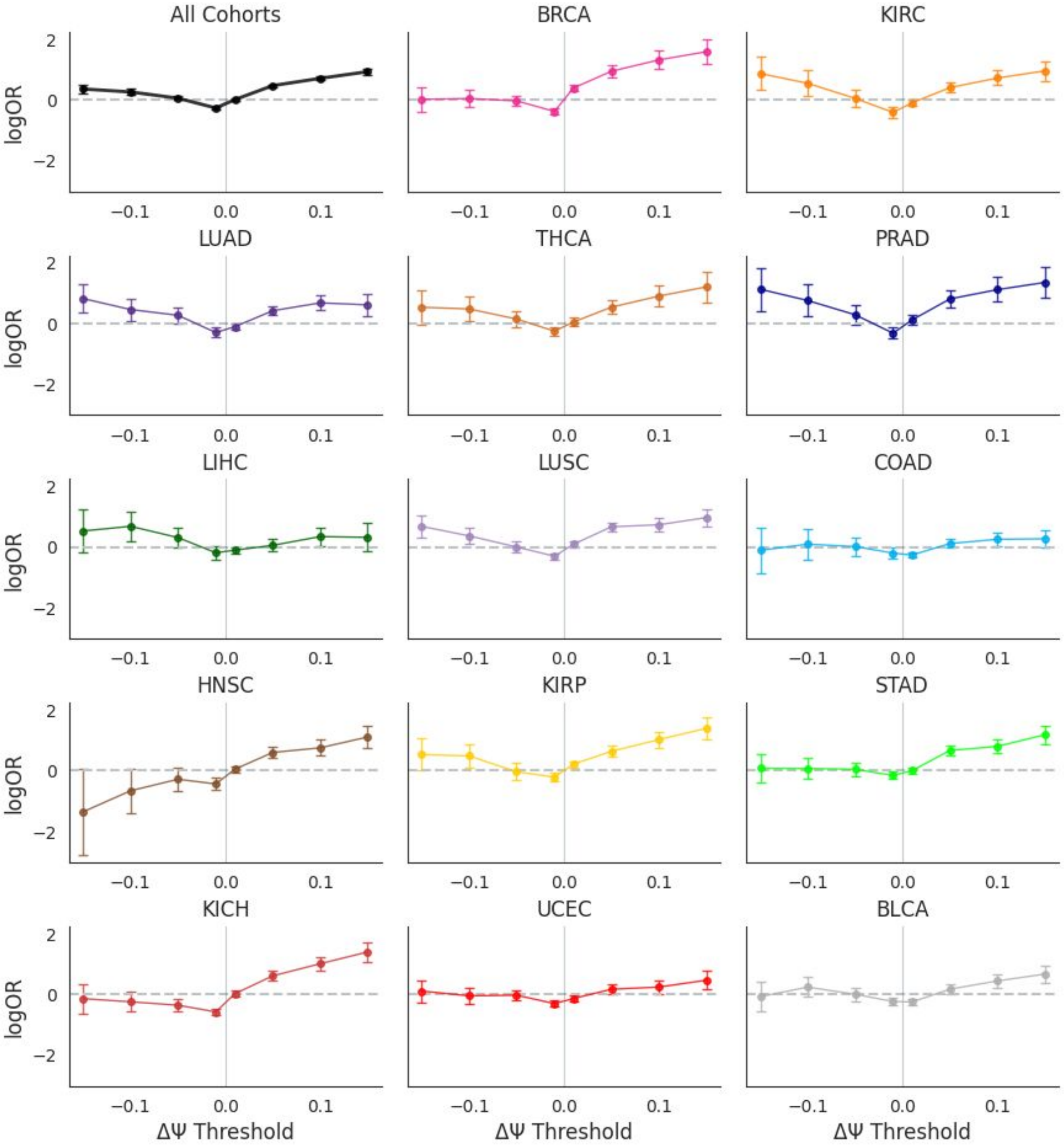

Figure S1: Association between unproductive splicing and gene expression at the cohort level across cancer cohorts. Log odds ratios for events with concordant changes between $\Delta\Psi$ and $LFC$ are shown for individual cancer cohorts and the pooled dataset across different $\Delta\Psi$ thresholds. For negative thresholds, events with $\Delta\Psi < t$ are assessed against $LFC > 0.5$; for positive thresholds, events with $\Delta\Psi > t$ are assessed against $LFC < -0.5$ Error bars represent 95% confidence intervals.

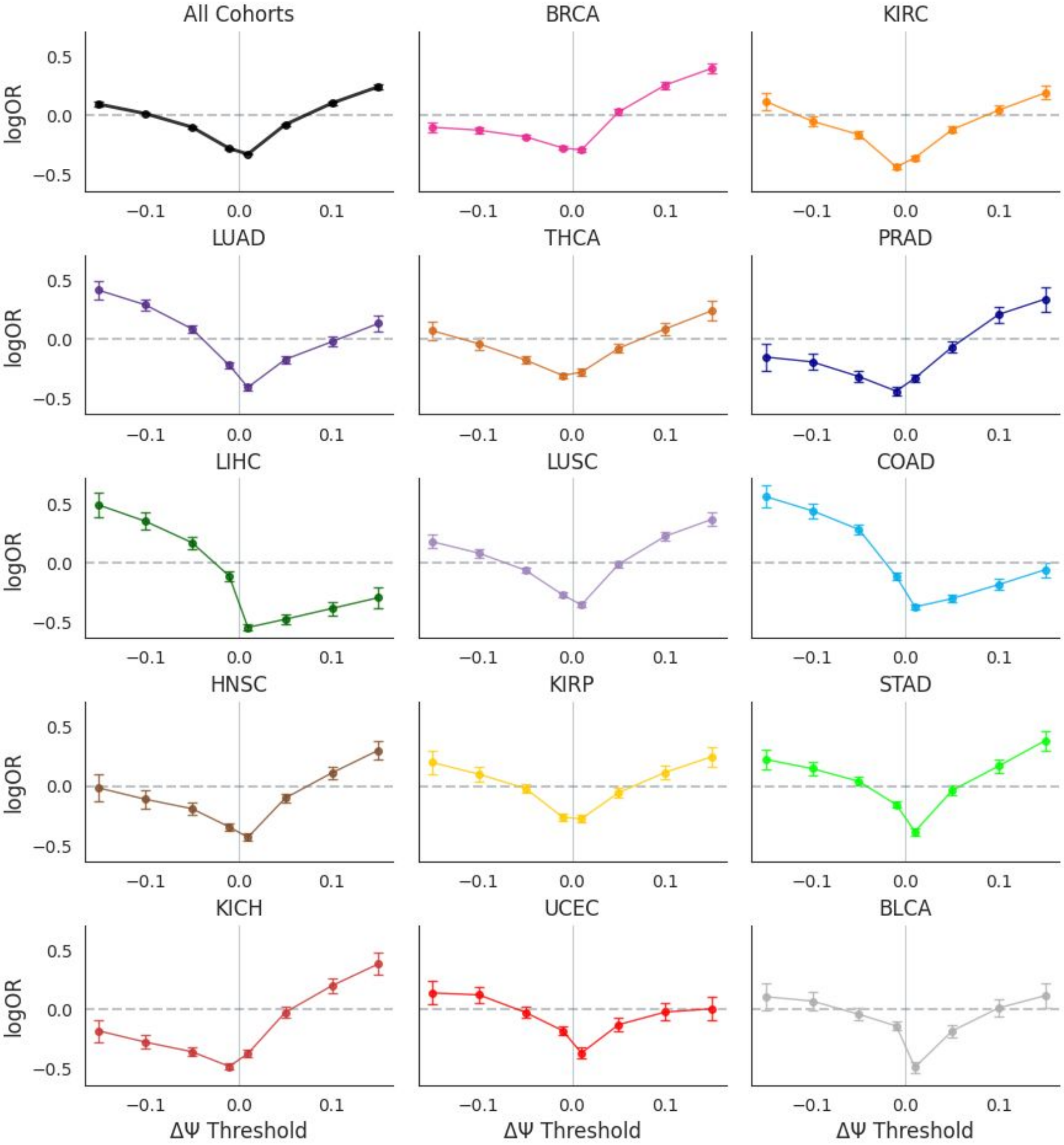

Figure S2: Association between unproductive splicing and gene expression at the sample level across cancer cohorts. The legend is the same as in Figure S1

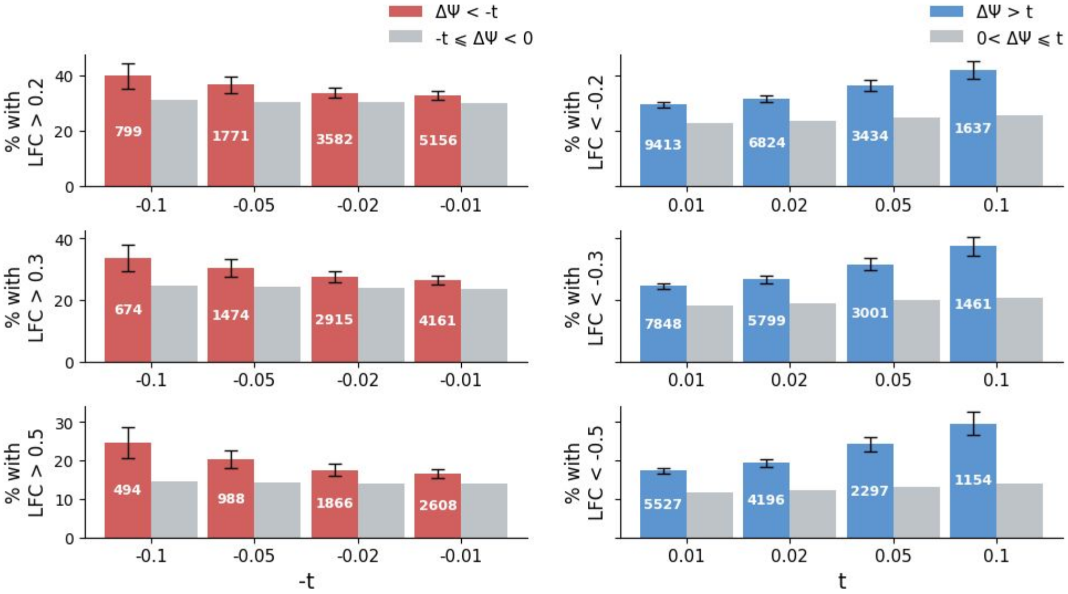

(A) Simple events

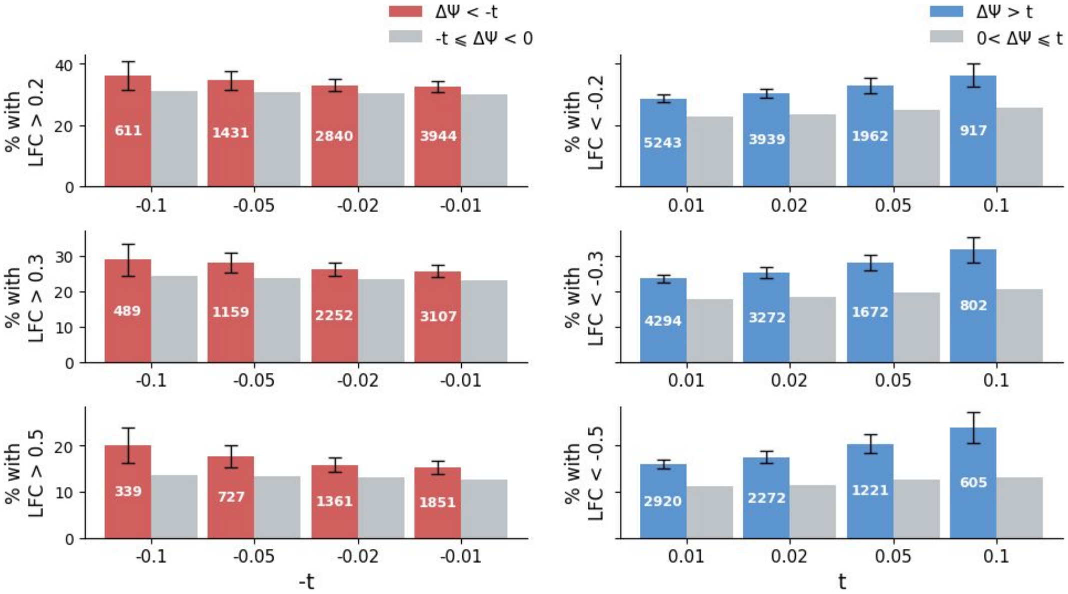

(B) Annotated events

Figure S3: Concodance in simple (A) and annotated (B) unproductive splicing events. Legend is as in Figure 1D.

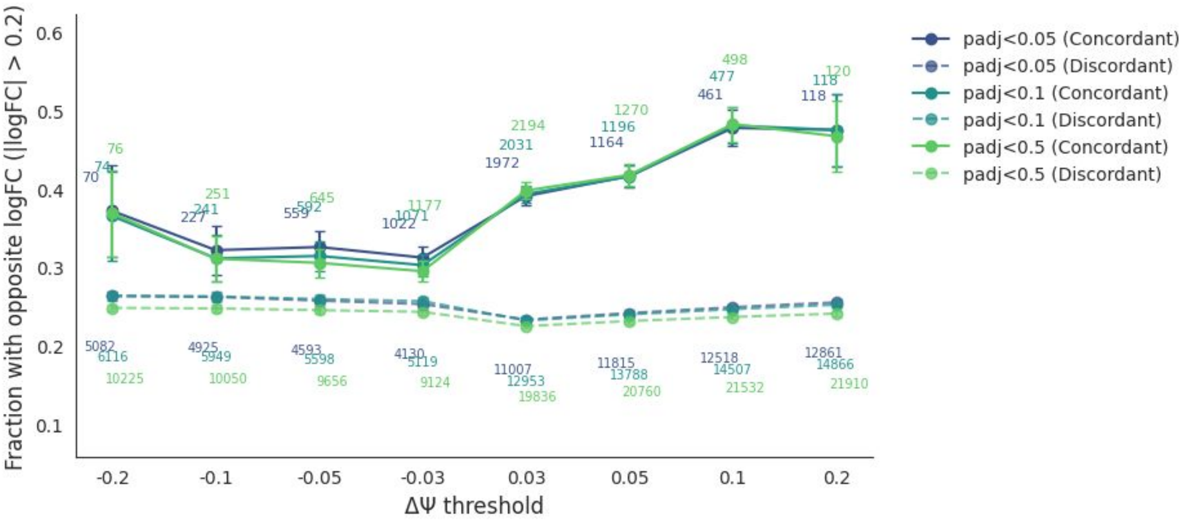

Figure S4: Proportions of unproductive splicing events with opposing directions of $\Delta\Psi$ and median $LFC$ and $|LFC| > 0.2$, compared between events with $|\Delta\Psi| > t$ and those with $0 < |\Delta\Psi| \leq t$, at different adjusted $P$-value thresholds for $\Delta\Psi$.

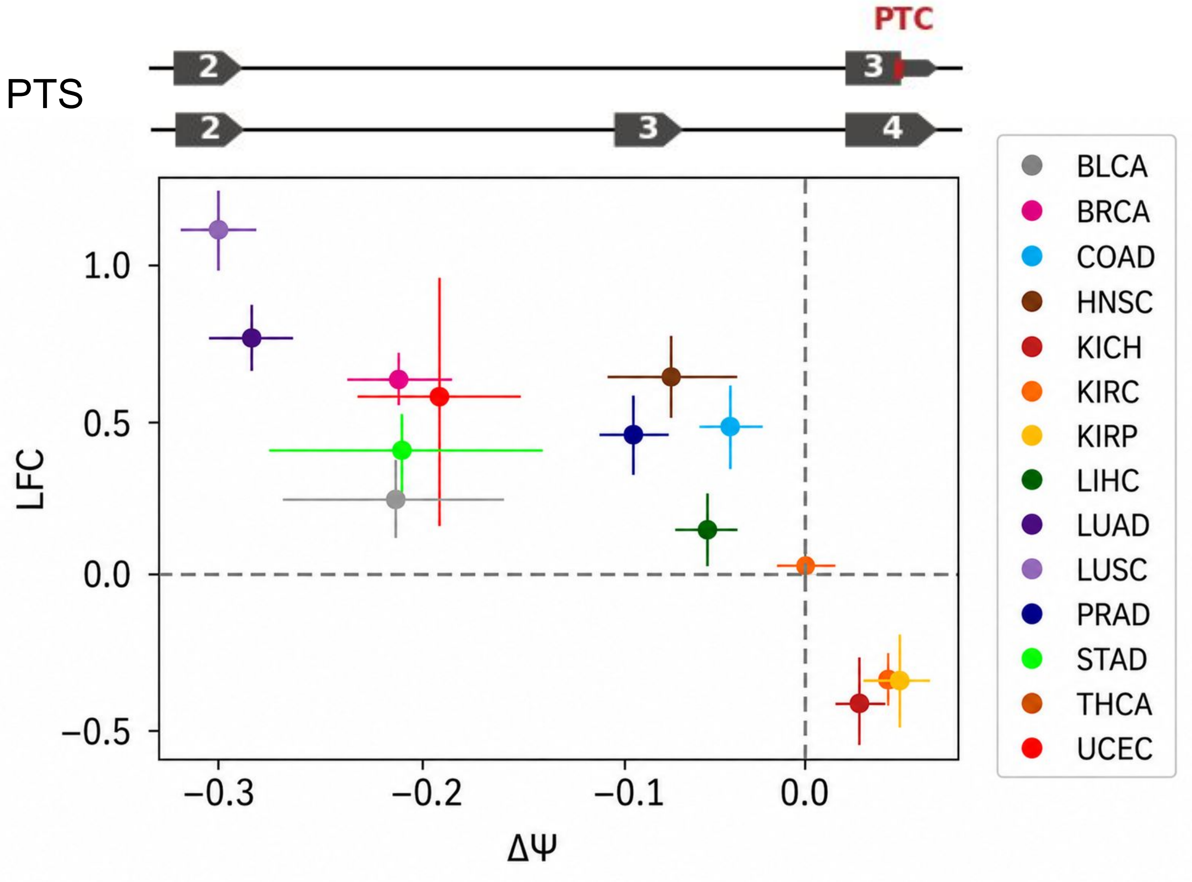

Figure S5: Recurrent concordant changes in *PTS* exon skipping event (upper panel) across cancer cohorts. The scatter plot shows cohort-level $\Delta\Psi$ and $LFC$, with each point representing the corresponding within-cohort medians and error bars indicating standard errors.

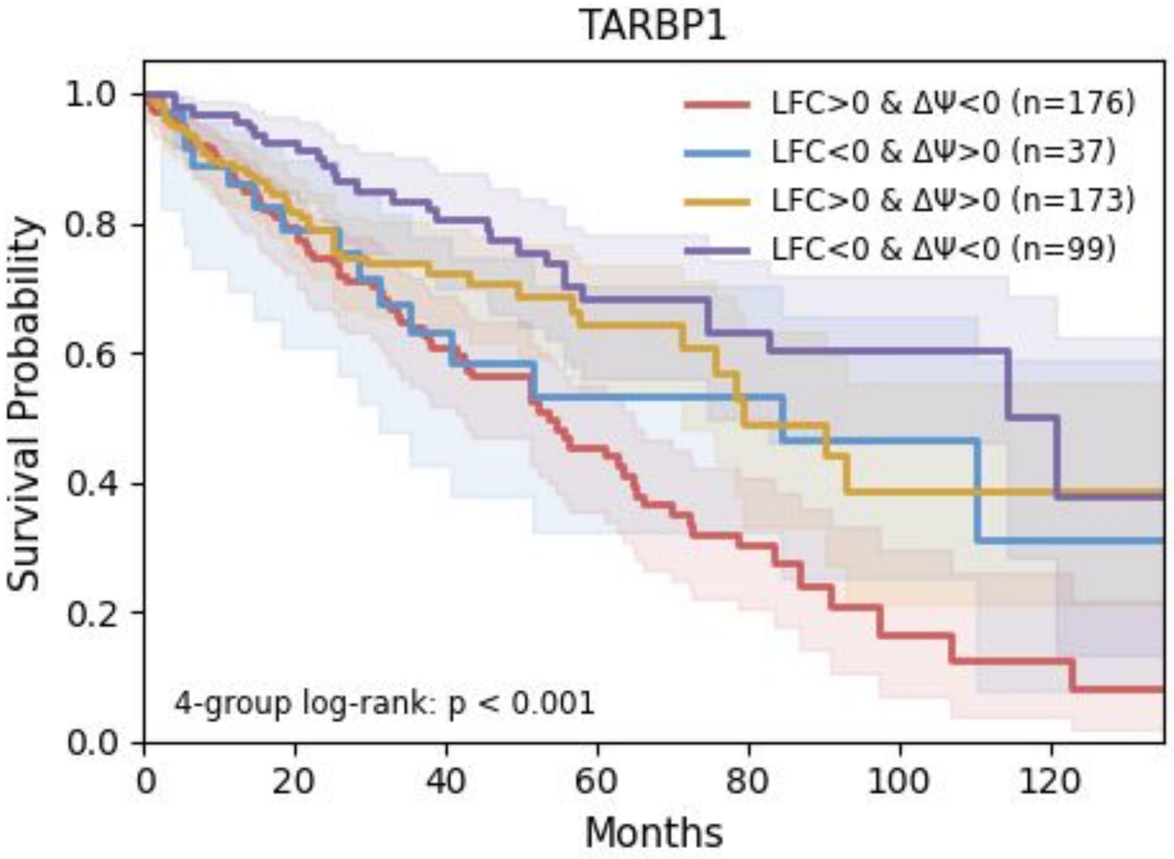

Figure S6: Kaplan–Meier curves for patients stratified into four groups according to the signs of $\Delta\Psi$ and $LFC$ for *TARBP1* poison exon inclusion event. Only samples with $|\Delta\Psi| > 0.01$ and $|LFC| > 0.2$ were included. Shaded areas represent 95% confidence intervals. The $p$-value was calculated using a four-group log-rank test.

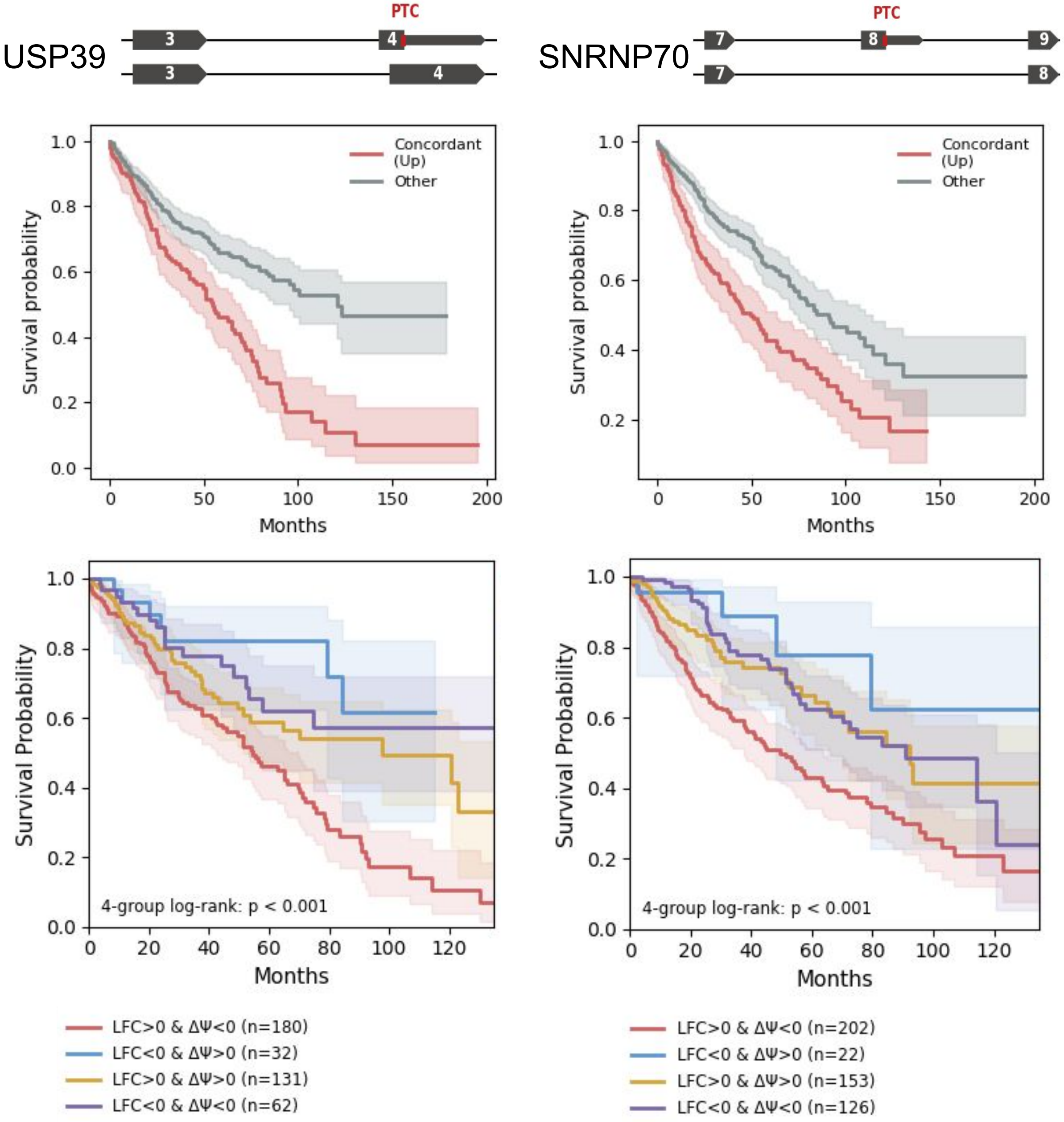

Figure S7: Overall survival according to changes in unproductive splicing and gene expression in USP39 and SNRNP70. The unproductive splicing events schemas and Kaplan–Meier curves for each gene. Patients were grouped according to concordant changes in splicing and gene expression or according to the four combinations of $\Delta\Psi$ and $LFC$ signs.

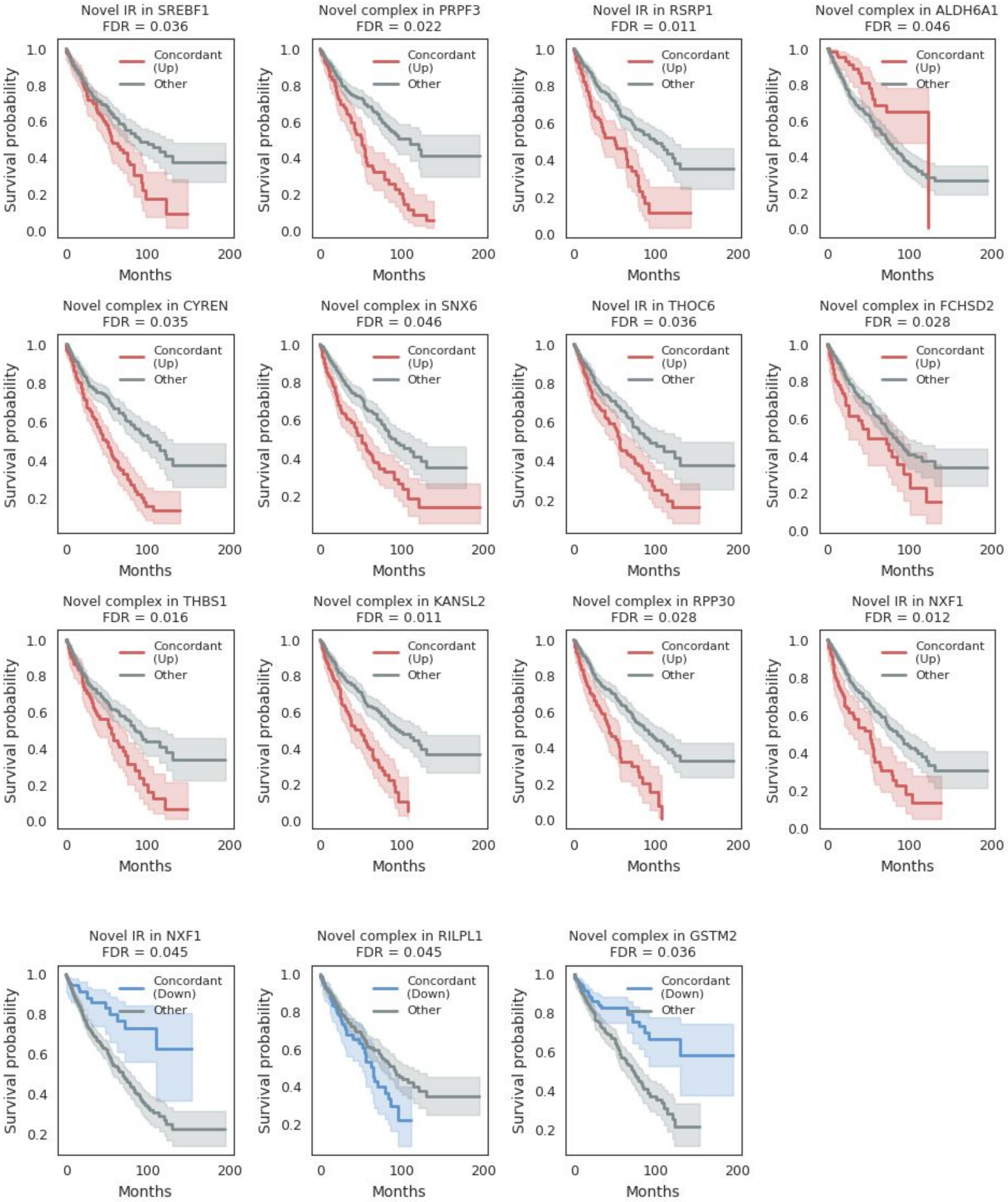

Figure S8: Unannotated events with significant differences in overall survival between patient groups. Kaplan–Meier curves compare patients with concordant changes in splicing and gene expression with all other patients for unannotated events.

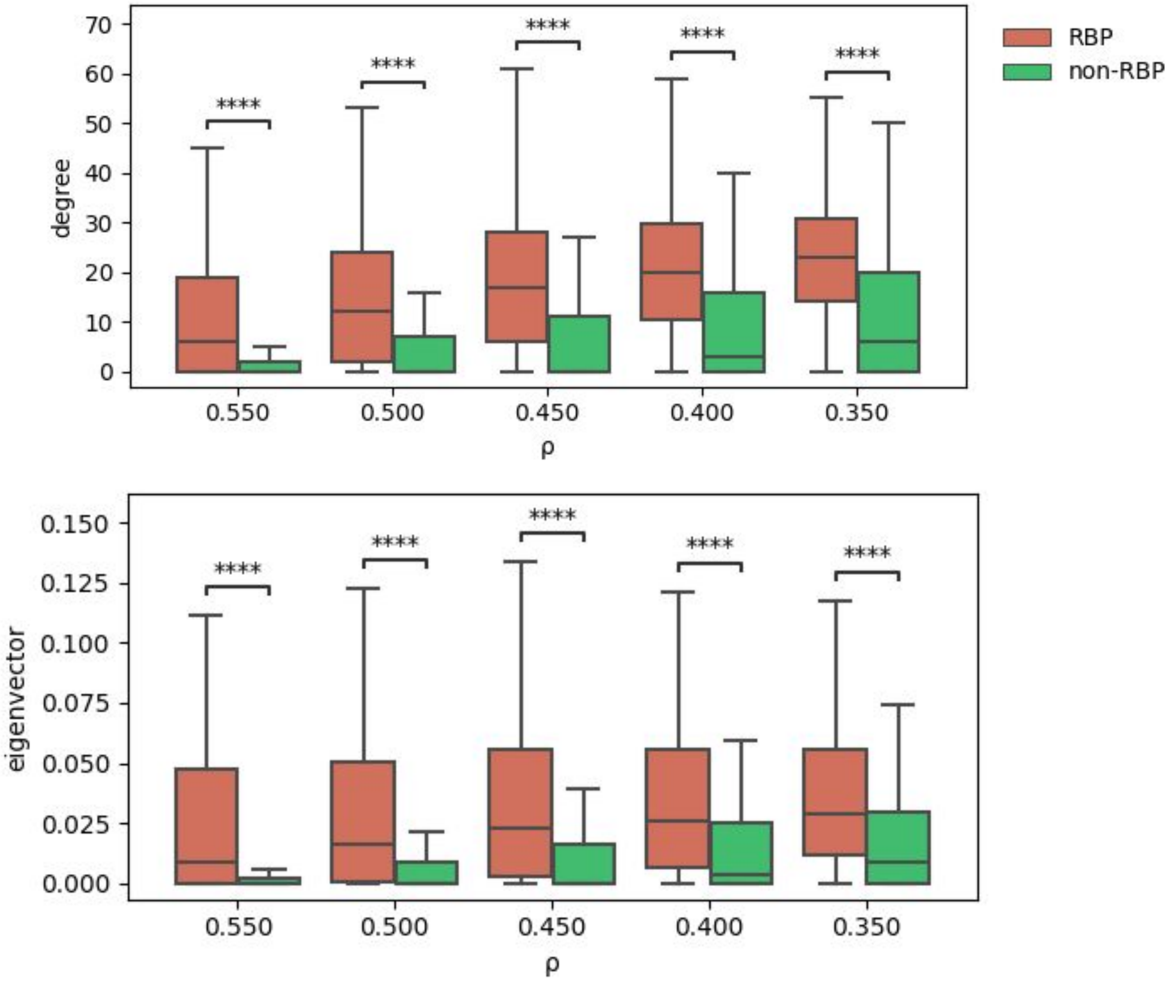

Figure S9: Degree and eigenvector centrality of RBP and non-RBP nodes in co-expression networks with the different values of the regularization parameter $\rho$.

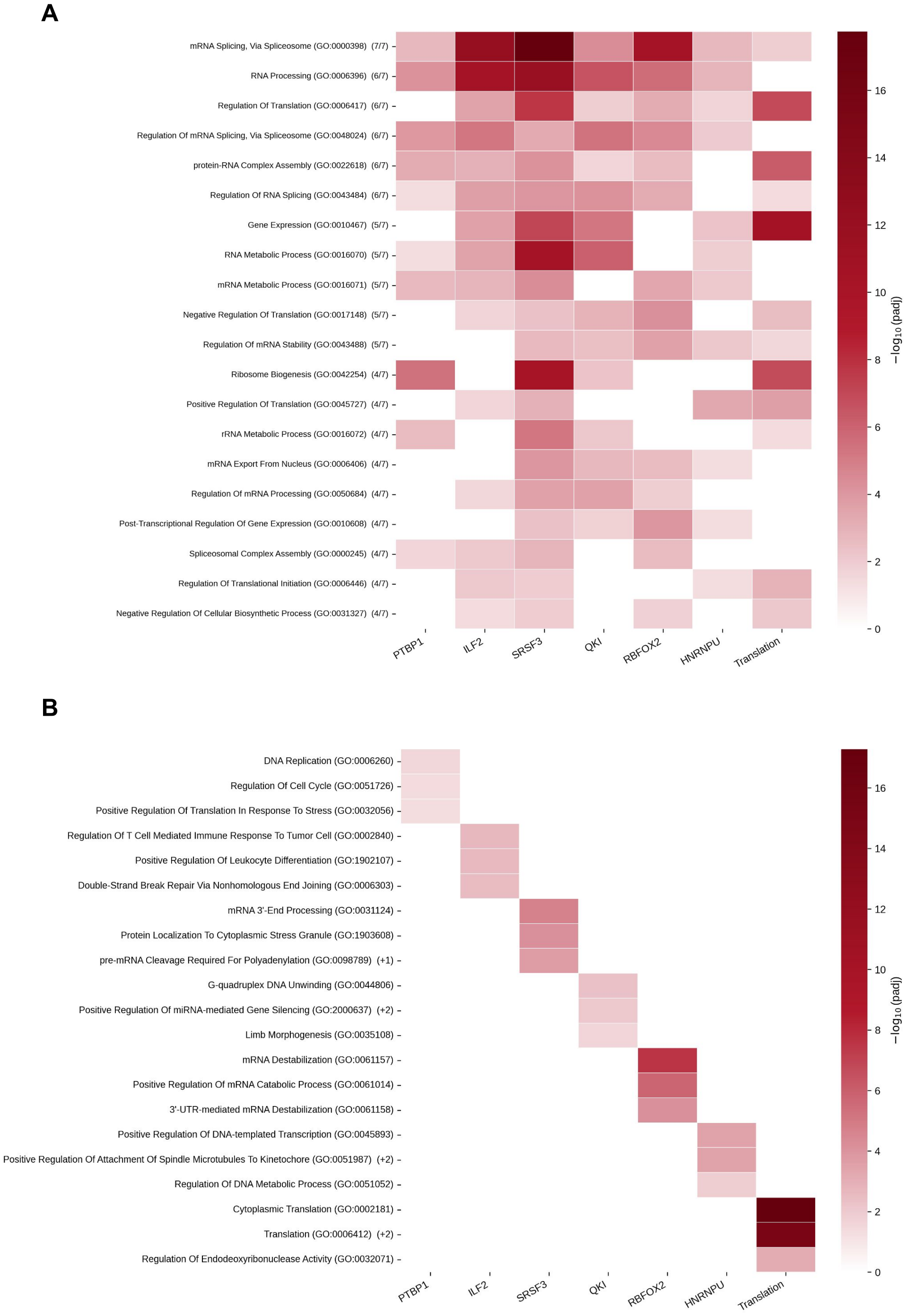

Figure S10: Shared (A) and module-specific (B) functional annotations of RBP co-expression communities.

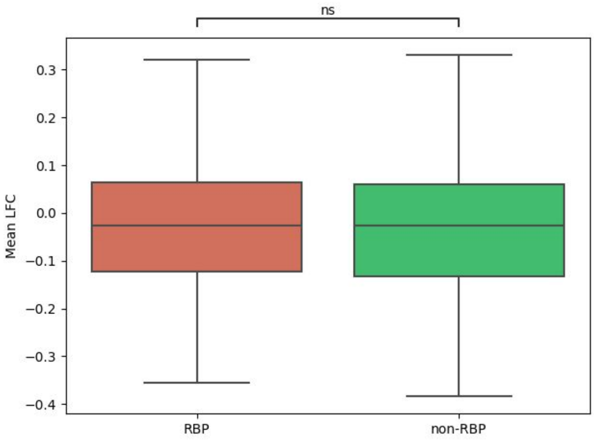

Figure S11: Mean $LFC$ in RBPs and non-RBPs selected for co-expression network construction.

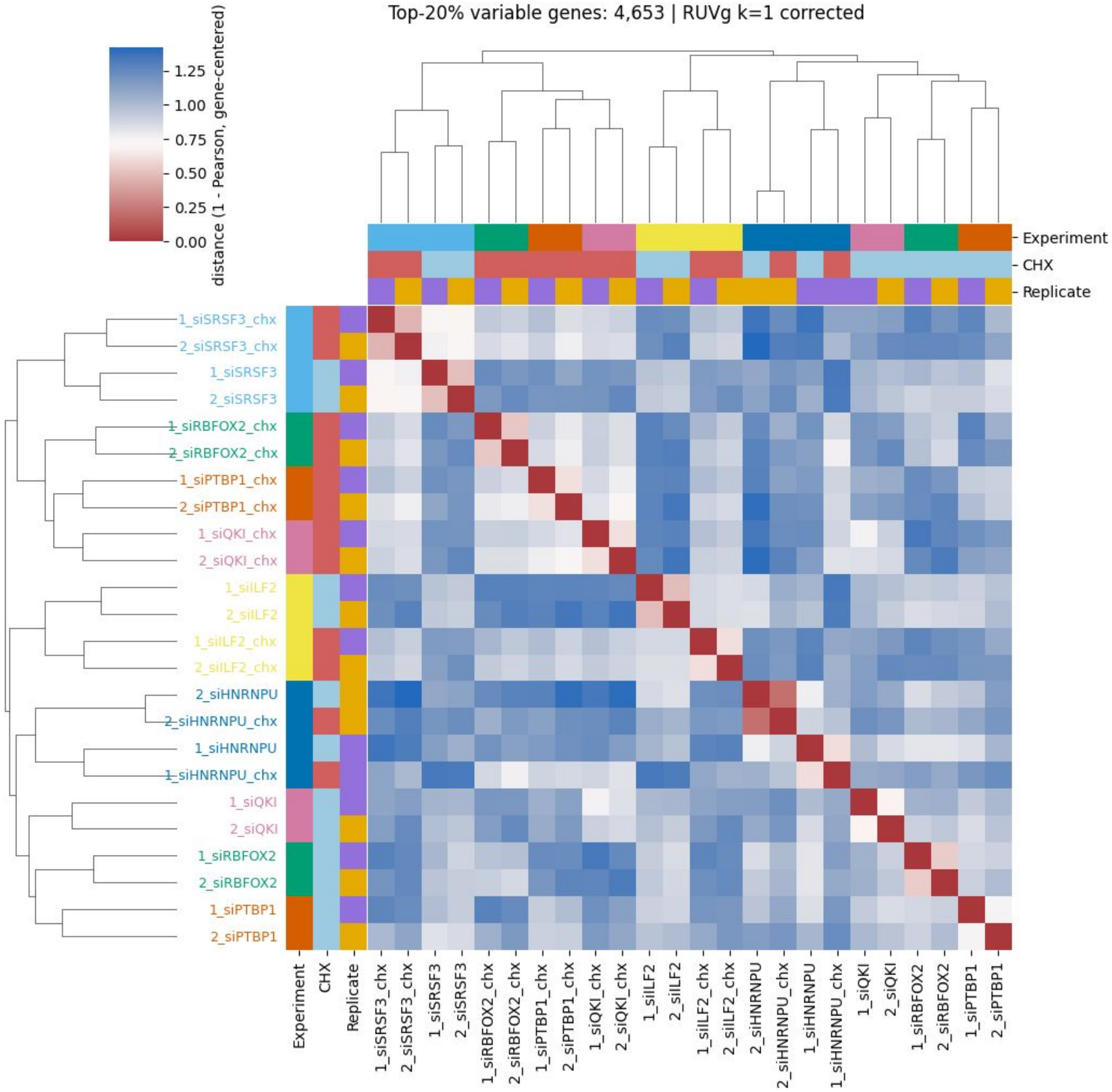

Figure S12: Replicate consistency of expression profiles after batch-effect correction. Sample-to-sample distance map (1 minus Pearson correlation, average linkage) computed on the top 20% most variable genes after RUVg-correction of the expression profiles ($k = 1$), across six RNA-binding/splicing regulator knockdowns.

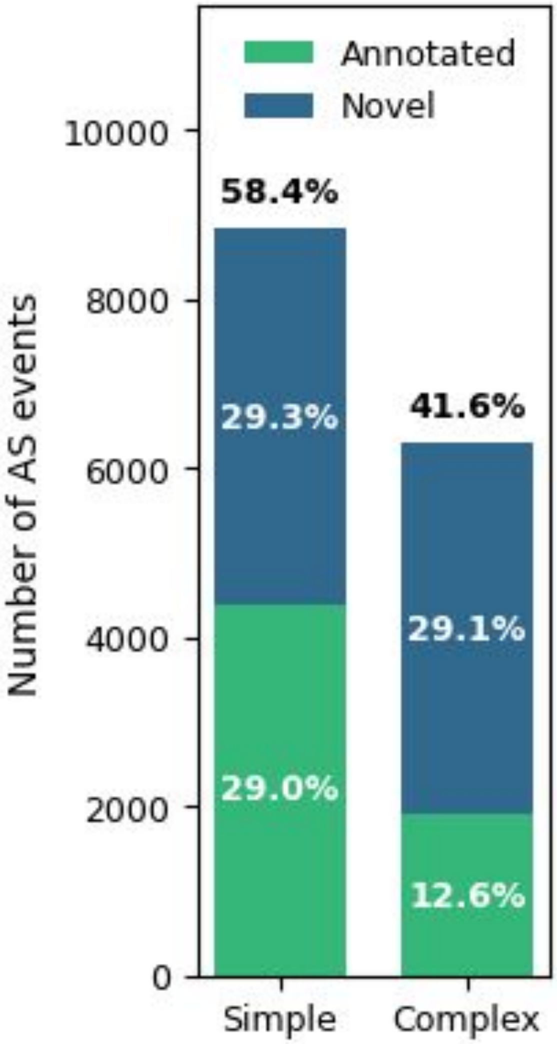

Figure S13: Proportions of simple and complex unproductive splicing events responding to at least one RBP knockdown under CHX treatment.

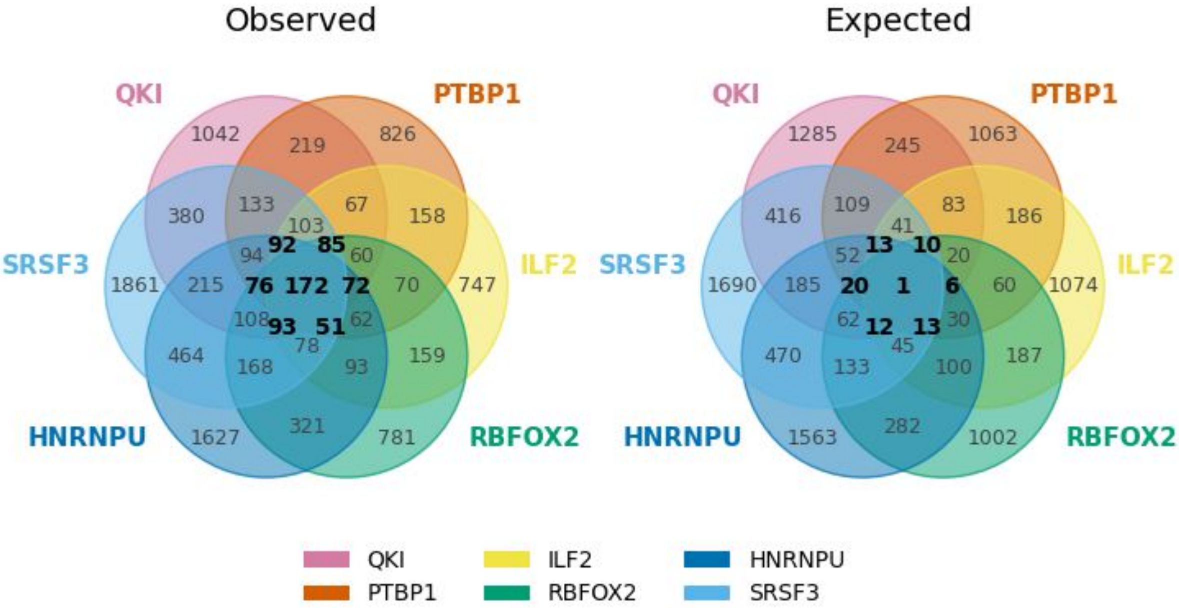

Figure S14: Sets of significantly altered unproductive splicing events overlapping among six RBP knockdowns without CHX treatment (BH-adjusted $P < 0.05$).

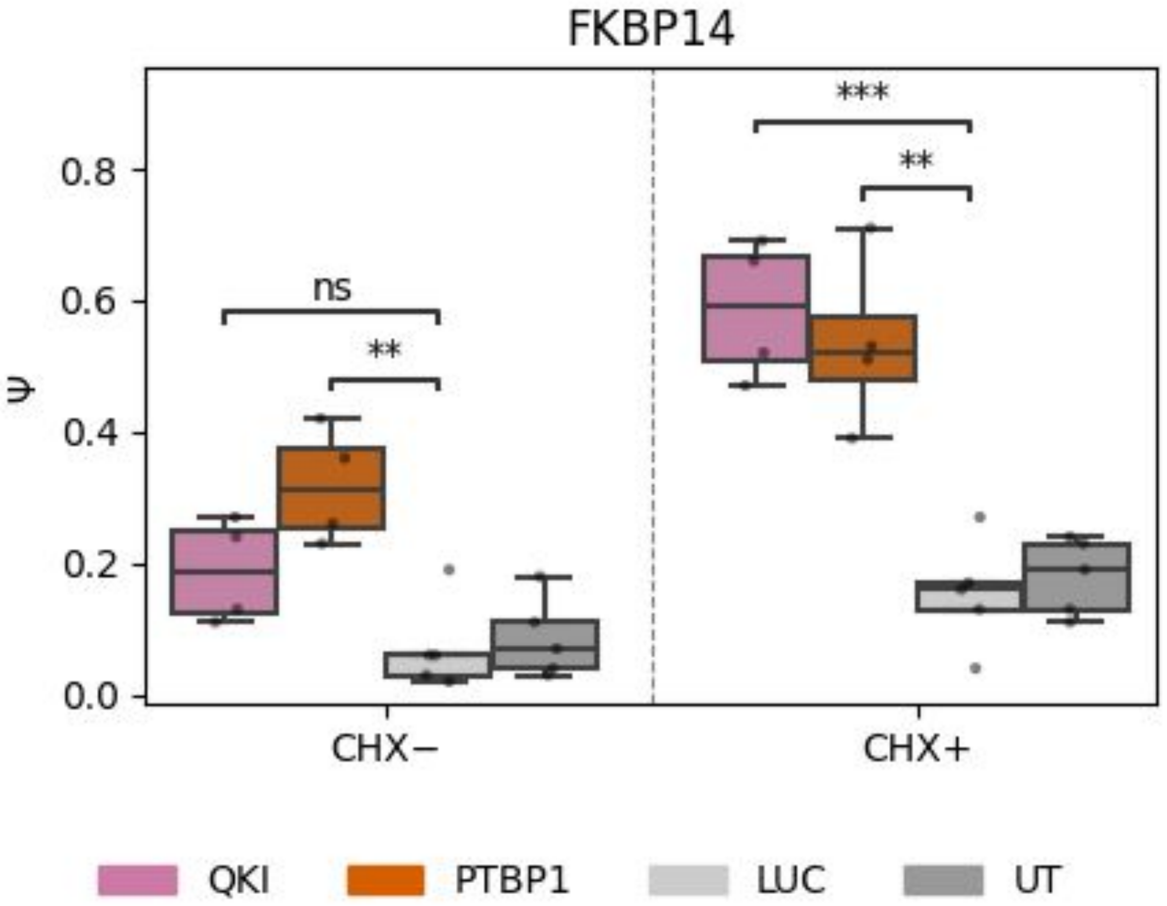

Figure S15: Experimental validation of RBP-mediated regulation of unproductive splicing in *FKBP14* in A549 cells.

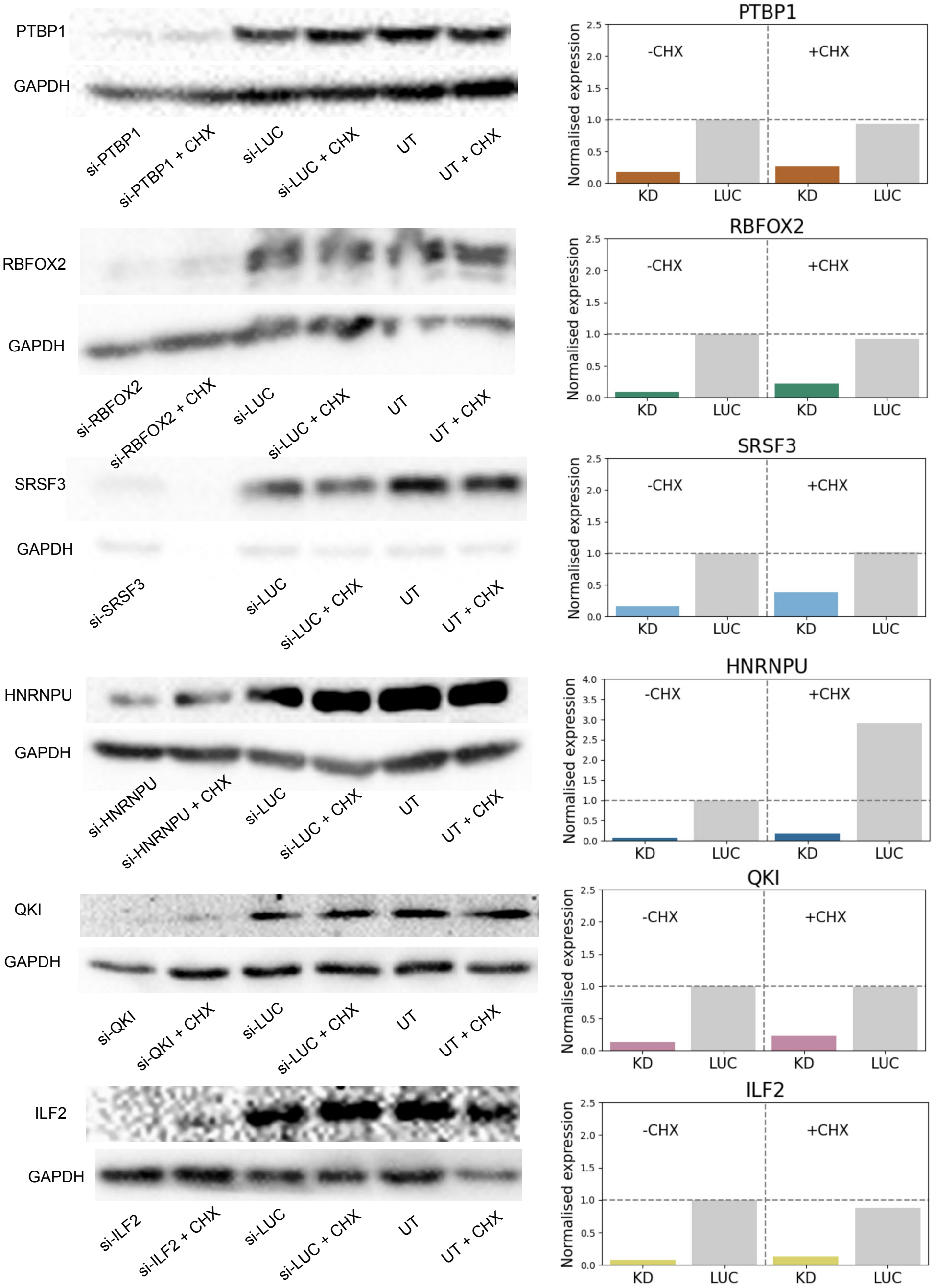

Figure S16: Validation of RBP knockdowns by Western-blotting and RT-qPCR with and without CHX treatment

| ID | Sequence |
| --- | --- |
| Si-LUC_sense | CUUACGCUGAGUACUUCGA |
| Si-LUC_antisense | UCGAAGUACUCAGCGUAAG |
| Si-PTBP1_sense | CUGUGCCUAGCAAUAUU |
| Si-PTBP1_antisense | AAUAUUGCUAGGCACAG |
| Si-ILF2_sense | CAAUGACUACAGGACACAA |
| Si-ILF2_antisense | UUGUGUCCUGUAGUCAUUG |
| Si-QKI_sense | GGACUUACAGCGAAACAAC |
| Si-QKI_antisense | GUUGUUUCGCUGUAAGUCC |
| Si-RBFOX2_sense | CAGACACAAAGUAGUGAAA |
| Si-RBFOX2_antisense | UUUCACUACUUUGUGUCUG |
| Si-SRSF3_sense | GAGUGGAACUGUCGAAUGG |
| Si-SRSF3_antisense | CCAUUCGACAGUUCCACUC |
| Si-HNRNPU_sense | CCUGGGAAUCGUGGCGGAUAU |
| Si-HNRNPU_antisense | AUAUCCGCCACGAUUCCCAGG |

Table S1: siRNA sequences.

| ID | Sequence |
| --- | --- |
| FKBP14_F | ATGGAAAAGAAGGAAAAGGTAAAATTCC |
| FKBP14_R | GGATCTTGGTCCATTTCGAATCTC |
| FKBP14_3aF_nmd | GTCTAGATCTGAAATGGTAAAATTCC |
| SAT1_F | ACTGCCTGGTTGCAGAAGTG |
| SAT1_R | AAACCAACAATGCTGTGTCCTTC |
| SAT1_3aR_nmd | AGCTAGAGACTGTAACCTTCCG |

Table S2: qPCR primers.

| ID | Sequence |
| --- | --- |
| FKBP14_FW | GAAAGCTCATCATTCCTCCTGC |
| FKBP14_RV | TCCATTTCGAATCTCCAGGAGATC |
| SAT1_F | ACTGCCTGGTTGCAGAAGTG |
| SAT1_RV | TGCCAATCCACGGGTCATAG |

Table S3: End-point PCR primers.

| Antibody | Producer |
| --- | --- |
| anti-PTBP1 antibody | Cloud-Clone Corp., PAC737Hu01 |
| anti-RBFOX2 antibody | Elabscience, E-AB-52909 |
| anti-QKI antibody | Affinity Biosciences, DF12715 |
| anti-ILF2 antibody | Elabscience, E-AB-64553 |
| anti-SRSF3 antibody | Affinity Biosciences, DF3230 |
| anti-HNRNPU antibody | FineTest, FNab03959 |

Table S4: Antibodies for Western Blotting.

| Cancer cohort | Number of tumor-normal pairs |
| --- | ---: |
| TCGA-BRCA | 112 |
| TCGA-KIRC | 72 |
| TCGA-THCA | 58 |
| TCGA-LUAD | 57 |
| TCGA-PRAD | 52 |
| TCGA-LIHC | 50 |
| TCGA-LUSC | 49 |
| TCGA-HNSC | 42 |
| TCGA-COAD | 41 |
| TCGA-KIRP | 31 |
| TCGA-STAD | 27 |
| TCGA-UCEC | 23 |
| TCGA-KICH | 23 |
| TCGA-BLCA | 19 |

Table S5: TCGA cancer cohorts and the respective numbers of samples.
